# A network of transposable elements regulates the inflammatory response in human sepsis

**DOI:** 10.64898/2026.12.14.773710

**Authors:** Alexendar R Perez, Orestes Mavrothalassitis, Adi X Mukund, Fengyun Xu, Courtney Vu, Elisia Leung, Grace Parker, Abilene Delgado, Nhu Huynh, Elizabeth L Whitlock, Gregory Chinn, Matthieu Legrand, Judith Hellman

**Affiliations:** Department of Anesthesia and Perioperative Care, University of California, San Francisco, San Francisco CA

**Author notes:** Equal Contribution (Orestes Mavrothalassitis, Adi X Mukund).

## Abstract

Transposable elements (TEs) are mobile, repetitive, genetic sequences that constitute nearly half the human genome. Despite being implicated in multiple inflammatory processes, little is known about their roles in initiating, sustaining, or modulating inflammation. Here, we examine data from septic patients to show that TEs contribute to the inflammatory response in human sepsis. Across four age cohorts, we show that inflammatory status, not age, correlates with TE expression. In human PBMCs, TEs are activated by inflammatory stimuli in a dose- and duration-dependent manner, and act as cis-regulatory elements for inflammation-modulated genes. We examine multiple clinical sepsis cohorts and show that TEs form a conserved network that activates during sepsis and distinguishes septic patients from healthy controls with the same fidelity as protein-coding genes. Single-cell RNA and ATAC profiling of critically ill septic patients reveals that this TE-network drives a gene regulatory response via transcription factor recruitment in a cell-type-specific manner, and failure to engage this network in naïve adaptive immune cells is associated with patient mortality. Altogether, this work establishes a regulatory role for inflammation-induced TEs in human sepsis and suggests that TE activation in sepsis may counteract maladaptive inflammatory pathways in septic patients.

**One Sentence Summary:** Inflammation-induced transposable elements form a conserved regulatory network in sepsis whose absence in naïve adaptive immune cells is linked to mortality.

## Introduction

Sepsis is an inappropriate and maladaptive systemic host immune response to infection (1). It accounts for approximately 20% of deaths worldwide and is the leading cause of in-hospital mortality (2,3). In the United States, sepsis care costs exceed $62 billion annually, with 50% of sepsis survivors suffering from long-term physical and neurocognitive impairments (4,5). Mortality from sepsis remains high, in part because the mechanisms underlying sepsis pathophysiology are poorly understood, which has hindered the development of effective therapies. Sepsis is fundamentally a disease of dysregulated, pathogen-induced, inflammation where death follows from end-organ injury thought to result from sustained inflammatory damage due to a disruption in the host’s ability to control and resolve inflammation (6). The exact mechanisms underlying this failure remain unclear; however, dysfunction of genetic regulatory networks that normally restrain systemic inflammation likely plays a role.

Transposable elements (TEs) act as regulatory elements in multiple inflammatory processes (7–10). TEs are ancient repetitive sequences that account for ∼45% of the human genome (11,12). They can transpose across DNA via either an RNA or a DNA-intermediate, using a copy-and-paste or cut-and-paste mechanism, respectively, though few human TEs retain this ability (13). TEs have been associated with numerous inflammatory pathologies such as cancer, neurodegenerative diseases, and viral infections, as well as aging (14–19). However, little is understood about how TEs initiate, sustain, or modulate inflammation in these settings. Oftentimes, TE effects are context-dependent or even opposing in similar inflammatory settings. For example, TE expression has been shown to correlate with an activated interferon response in systemic lupus erythematosus, but also TE exonization can generate interferon isoforms that inhibit interferon signaling in human cells infected with SARS-CoV-2 and dengue virus (20,21).

While TEs can play regulatory roles in disease, their regulation is complex and predominantly repressive. TE loci are silenced through a combination of heterochromatinization, DNA-methylation, and, in some contexts, small-RNA-mediated-silencing (22–25). These repressive controls weaken over a lifespan and during inflammation, and TE de-repression is observed with aging (26). Although TE expression generally increases with age, its expression is only weakly a function of chronological or biological age (27). Aging and inflammation are often concurrent but likely affect TE regulation independently. The difficulty in delineating the role of inflammation and aging on TE expression is twofold. First, many healthy older individuals carry subclinical inflammatory burdens, and second, the extent to which TEs promote inflammation versus are responsive to inflammation is not firmly established.

We hypothesized that inflammation directly impacts TE regulatory dynamics in human immune cells exposed to clinically relevant levels of microbial inflammatory triggers. Here, we show that TE expression follows inflammatory status rather than age, and that it is dose and duration-dependent on inflammation. We show that inflammation-induced TEs act as distal regulatory elements to inflammation-induced genes. Furthermore, we show that TEs are as capable as genes in discriminating and predicting human sepsis, and that a TE-dominant-network was present across multiple independent human sepsis cohorts. Using primary human sepsis samples, we demonstrate that TEs act as sepsis-specific regulatory elements in a cell-type-specific manner, and that the absence of the TE-dominant-network in naïve adaptive immune cells of septic patients was associated with sepsis mortality.

## Results

### TE expression follows inflammatory status and not age

To independently assess the role of age and inflammation on TE expression, 29 healthy individuals were recruited as part of the SITE clinical study (NCT06809868) (Fig. 1a). The 29 individuals were divided into a younger adult cohort (age ≤ 45, n=15, young) and an older adult cohort (age ≥ 65, n=14, aged). To minimize differences in inflammatory background, each participant underwent a clinical interview and exam by a licensed physician to exclude inflammatory conditions (Supplemental Document 1), and blood was collected by venipuncture. Their blood underwent bulk RNA-sequencing, and clinical inflammatory testing, where procalcitonin, erythrocyte sedimentation rate (ESR), anti-nuclear antibody (ANA), C-reactive protein (CRP), white blood cell count (WBC), and platelet levels were assessed. Baseline levels of all clinical inflammatory tests were not significantly different between the SITE young and aged cohorts (Fig. 1b). Together, these results indicate the SITE cohorts had comparable inflammatory backgrounds. We compared our results with PBMC sequencing data from Morandini et al., which sampled 159 individuals across the age spectrum as part of an investigation of healthy aging (28). To allow direct comparison, the Morandini data was subset into identical young (age ≤ 45, n = 78) and aged (age ≥ 65, n = 18) cohorts matching those in the SITE study (Fig. 1c).

**Fig 1:**
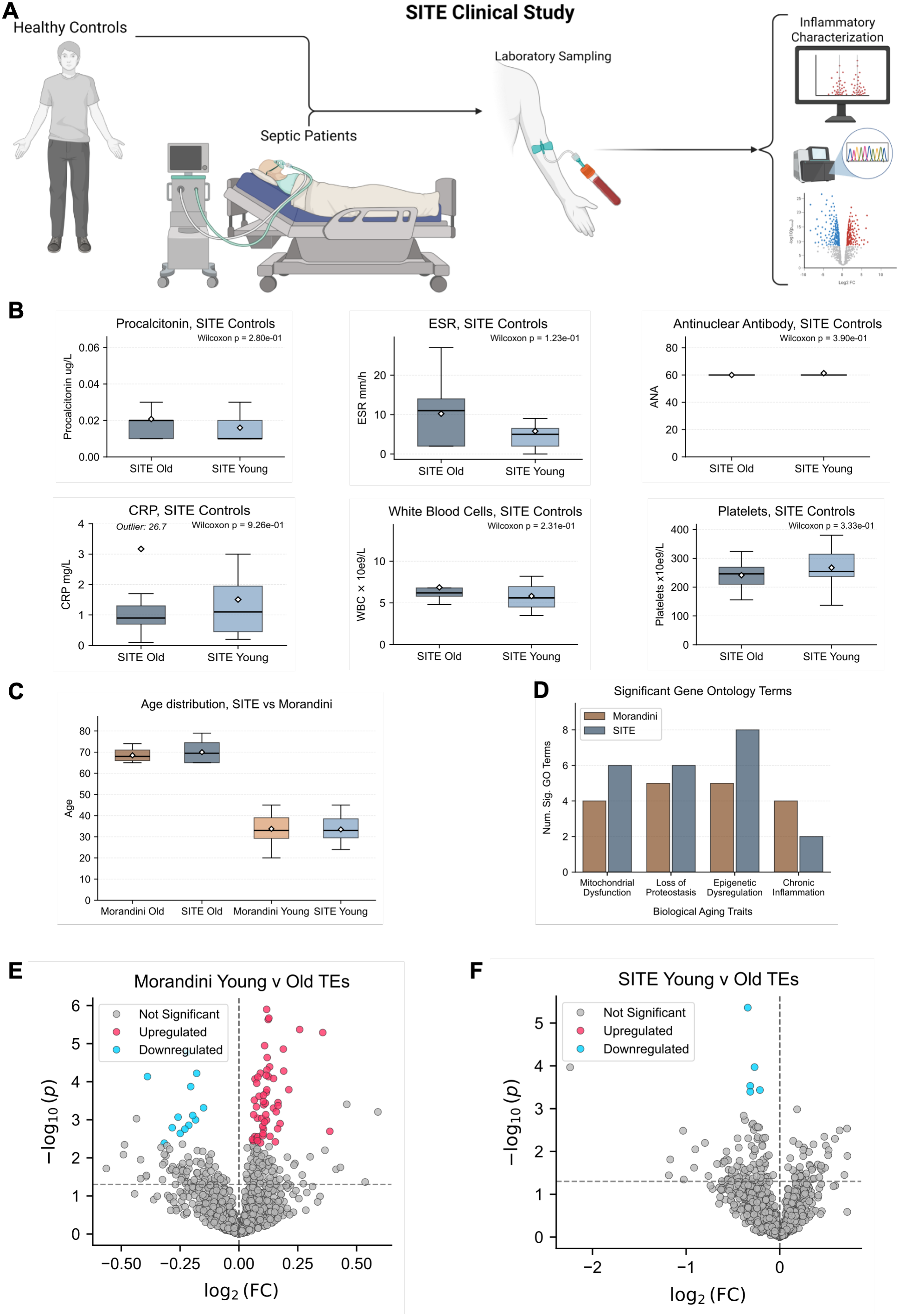
Increased transposable element expression is associated with inflammation independent of age. A) Cartoon of SITE study participant’s blood processing B) Boxplots representing the range of clinical inflammatory laboratory values taken from the SITE aged cohort (age ≥ 65) and the SITE younger cohort (age ≤ 45). The midline represents the median value. The white diamond represents the mean. Significance was determined using the Wilcoxon Ranked Sum Test. C) Boxplots showing age distributions of SITE and Morandini young and aged cohorts. In both datasets the aged cohort was defined as having age ≥ 65 and the young cohort was defined as having an age ≤ 45. Both cohorts reflect healthy individuals. D) Bar plot showing the quantity of significant gene ontology terms in either the Morandini or SITE datasets that fall under common traits of biological aging. The traits include mitochondrial dysfunction, loss of proteostatis, epigenetic alteration/dysregulation, and chronic inflammation. Gene ontologies were determined using significantly expressed genes when comparing the aged and young cohorts in either the Morandini or SITE datasets respectively. Significant genes were defined as having a q-value ≤ 0.05. E) Volcano plot from the Morandini dataset. The volcano plot represents differentially expressed transposable element subfamilies when comparing the Morandini young and aged cohorts. F) Volcano plot from the SITE dataset. The volcano plot represents differentially expressed transposable element subfamilies when comparing the SITE young and aged cohorts.

We used bulk RNA-sequencing data from PBMCs to assess differences in biological age and inflammatory background between the SITE and Morandini cohorts. Gene expression analyses comparing young and aged in each study revealed numerous expression changes (Supplemental Fig. 1a,b); gene ontology analyses of significant genes revealed characteristic terms of biological aging that were similar across both the SITE and Morandini studies (Fig. 1d). Notably, gene set enrichment analysis (GSEA) of differentially expressed genes revealed a signficant inflammatory response between young and aged in the Morandini study, but not in the SITE study (Supplemental Figs. 1c,d). These results persisted even after the Morandini young cohort was downsampled (young = 15, aged = 18) to match the quantity of individuals in the SITE young cohort (Supplemental Fig. 1e,f). Levels of senescence between young and aged cohorts were also significantly elevated in Morandini but not in SITE (Supplemental Figs. 1g,h). Altogether, these results indicate that while the SITE and Morandini cohorts featured similar chronological and biological age distributions, they differed in their inflammatory backgrounds.

To assess the relative contributions of age and inflammation to TE expression, we quantified transposable element expression across young and aged cohorts using TEtranscripts (29). Comparing TE expression differences between SITE cohorts demonstrated few significant TEs (n = 5), while the same comparison across Morandini cohorts showed substantially more significant TEs (n = 69) (Fig. 1e, f). As before, this increase in TE expression (n = 78) persisted even after downsampling the Morandini young cohort (young = 15, aged = 18) (Supplemental Fig. 1i). Analysis of the SITE cohort data revealed that the few TEs with statistically significant expression changes were all downregulated LINEs (L1MA3, L1PA11, L1PA2, L1PA7, and L1PB1). In contrast, LINEs and DNA elements comprised the vast majority of the significantly upregulated TE subfamilies in the Morandini data; all significantly downregulated TE subfamilies in the Morandini data were of the LTR or SVA families (Supplemental Fig. 1j). Interestingly, LINE expression in humans has been associated with cellular senescence, aging, and novel insertion events in the aged human brain (18,30). Overall, the SITE dataset featured a relatively constant inflammatory background across age cohorts and relatively few statistically significant changes in TE expression; in contrast, the Morandini dataset demonstrated changes in inflammatory background between age cohorts that were matched with changes in TE expression. Altogether, these results showed that TE expression changes correlated more strongly with inflammatory status than with biological or chronological age.

### Inflammation induces TE expression in a dose- and duration-dependent manner

To directly assess how TE expression changes as a function of inflammation, we treated primary human PBMCs from a non-inflamed young male donor with low-dose (1 ng/mL) or high-dose (1000 ng/mL) LPS for 2 or 24 hours, alongside unstimulated controls (Fig. 2a). Each testing group consisted of four technical replicates taken from the same venipuncture batch. We first confirmed robust inflammatory response as indicated by levels of IL-1 beta, IL-6, IL-8, TNF-alpha, and IL-10 (Fig. 2b, Supplemental Fig. 2a). We then performed bulk RNA-sequencing and used Telescope to quantify TE expression at individual loci, enabling us to assess locus-level changes in response to LPS (31). Loci detected in all samples were assessed for differential expression, with those having significant expression differences (q ≤ 0.05) being retained for further analysis.

**Fig. 2:**
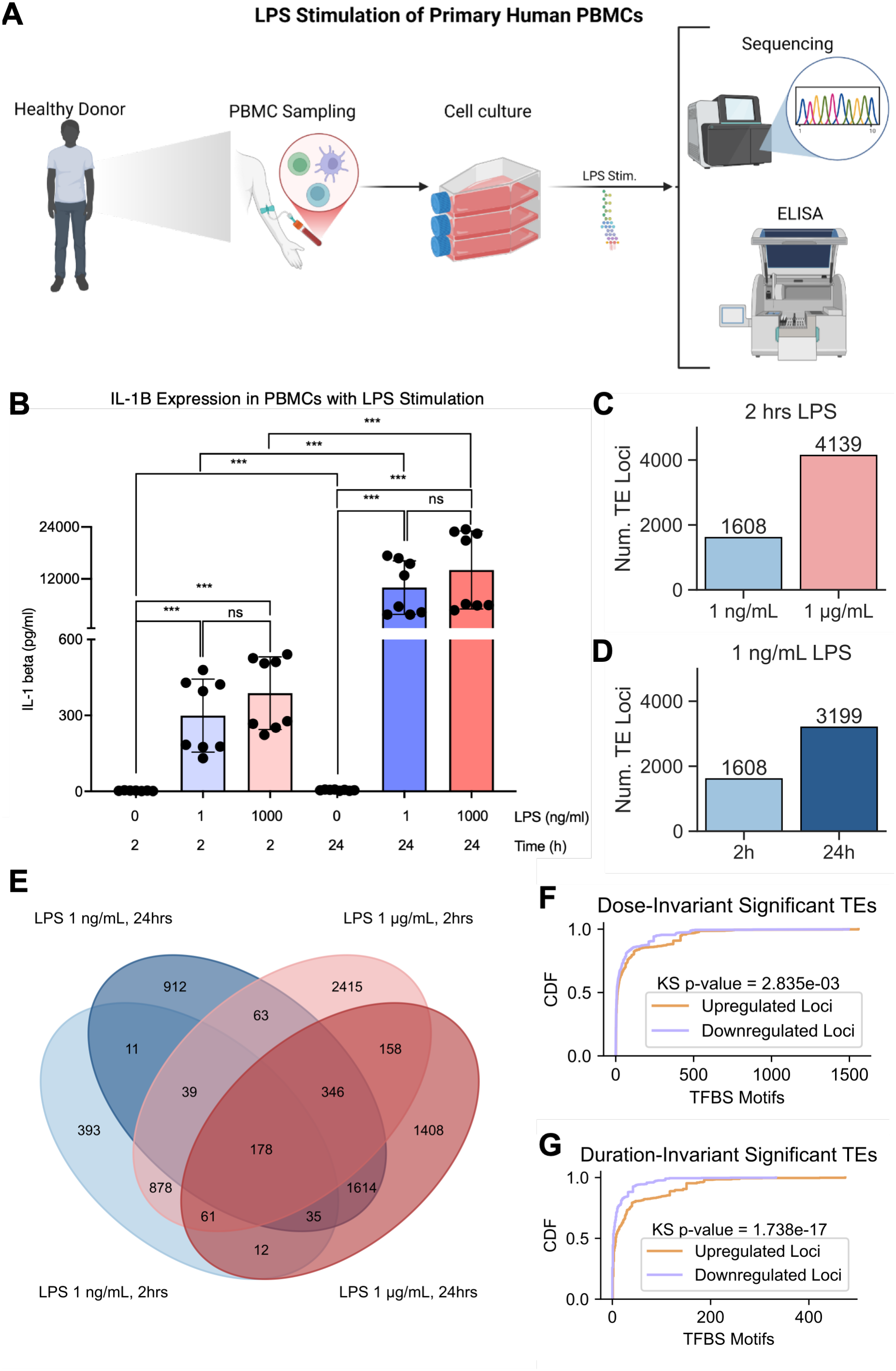
Inflammation increases transposable element expression in a dose and duration of stimulus dependent manner. A) Cartoon showing human primary PBMCs from non-inflamed male being isolated, stimulated with LPS, and subject to inflammatory testing and sequencing B) IL-1 beta levels of primary human peripheral blood mononuclear cells (PBMCs) following no dose, low dose (1ng/mL) and high dose (1000ng/mL) LPS for either 2 or 24 hours. Significance assessed by Wilcoxon Ranked Sum Test. C) Bar plot showing quantity of differentially expressed transposable element loci in primary human PBMCs following either low or high dose LPS stimulation at 2 hours. D) Bar plot showing quantity of differentially expressed transposable element loci in primary human PBMCs following low dose LPS stimulation for either 2 or 24 hours. E) Venn diagram showing significant differentially expressed transposable element loci across all stimulation conditions: LPS low and high dose with duration of either 2 or 24 hours. F) Cumulative distribution function (CDF) plot showing quantity of transcription factor binding site (TFBS) motifs in differentially expressed, dose invariant, transposable element loci. Dose invariant transposable elements are those transposable elements that are significantly expressed regardless of the dose of LPS used. A significant difference exists between upregulated and downregulated dose invariant transposable element loci (p-value = 2.835e-03). Significance is assessed by the Kolmogorov-Smirnov test. G) CDF plot showing quantity of TFBS motifs in differentially expressed, duration of stimulus invariant, transposable element loci. Duration of stimulus invariant transposable elements are those transposable elements that are significantly expressed at both 2 or 24 hours following LPS stimulation. A significant difference exists between upregulated and downregulated dose invariant transposable element loci (p-value = 1.738e-17). Significance is assessed by the Kolmogorov-Smirnov test.

To test whether TE expression changed in a dose-dependent manner, we quantified the number of TEs with statistically significant changes following low- and high-dose LPS stimulation. A total of 1608 significant TE loci were present in primary PBMCs following low-dose LPS for 2 hours, which increased to 4139 loci when stimulated with high-dose LPS for the same interval (Fig. 2c). Furthermore, TE expression showed a duration-of-stimulus dependence with LPS. When primary PBMCs were stimulated with low-dose LPS for 2 hours, a total of 1608 significant TE loci were present; this increased to 3199 loci with 24 hours of low-dose LPS (Fig. 2d). The number of significant TE loci in PBMCs did not change notably between 2- and 24-hour durations of high-dose LPS stimulation, suggesting a possible saturation effect (Supplemental Fig. 2b).

Although the number of differentially expressed TE loci generally increased with increasing LPS dose and duration, each condition involved a largely distinct set of loci rather than an expanding set of shared ones (Fig. 2e). This was especially pronounced between the 2- and 24-hour high-dose conditions, suggesting that stronger or longer stimulation did not simply activate more of the same TEs, but instead engaged different TE loci depending on the specific dose and duration. Given this sensitivity, we investigated TE loci that changed in the same direction regardless of condition: loci significantly up- or downregulated at both low and high LPS doses (dose-invariant TEs), and loci that changed in the same direction at both 2 and 24 hours (time-invariant TEs). Within each group, we compared the number of transcription factor binding site (TFBS) motifs in upregulated versus downregulated loci. Within both groups, upregulated TEs possessed significantly more TFBS motifs than downregulated TEs (Fig. 2f,g). The specific TFBS motifs that were relatively enriched in upregulated TE loci compared to downregulated TE loci included MEIS1, which is critical for hematopoiesis, as well as immune-associated transcription factors (TFs) such as NFATC3, NFATC1, ARID3A, SOX10, IKZF2, and POU6F1 (Supplemental Fig. 2c). Taken together, these results show that TE expression follows a dose- and duration-dependent pattern with LPS and that induced TE loci contained hematopoietic and immunologic TFBS motifs.

### Inflammation-induced TEs act as distal regulatory elements for inflammation-modulated genes

We next asked whether LPS-induced TEs possessed characteristics of distal regulatory elements (Fig. 3a). We looked at data from Harrison et al., which exposed PBMCs from 103 healthy individuals to either media alone or a fixed dose of LPS (32). We used VIPER, a method that assesses TF activity based on expression changes of a TF’s known target genes, to elucidate which TFs were most responsive to LPS (33). Stimulation with LPS showed increased activity in known inflammatory activators such as STAT1, NFKB1, and JUN, as well as decreased activity in TFs such as MXI1, ZEB1, and ZNF263 (Fig. 3b). Next, we quantified locus-specific TE expression using Telescope, retaining loci that were present across samples, to identify which TEs were differentially expressed in response to LPS stimulation. We assessed these TEs for the presence of VIPER significant TFBS motifs, and found that the majority of these TEs were associated with decreased TF activity after LPS (Fig. 3c). This raised the possibility that these TEs served as regulatory elements for target genes at baseline, and that LPS disrupted these existing regulatory relationships.

**Fig. 3:**
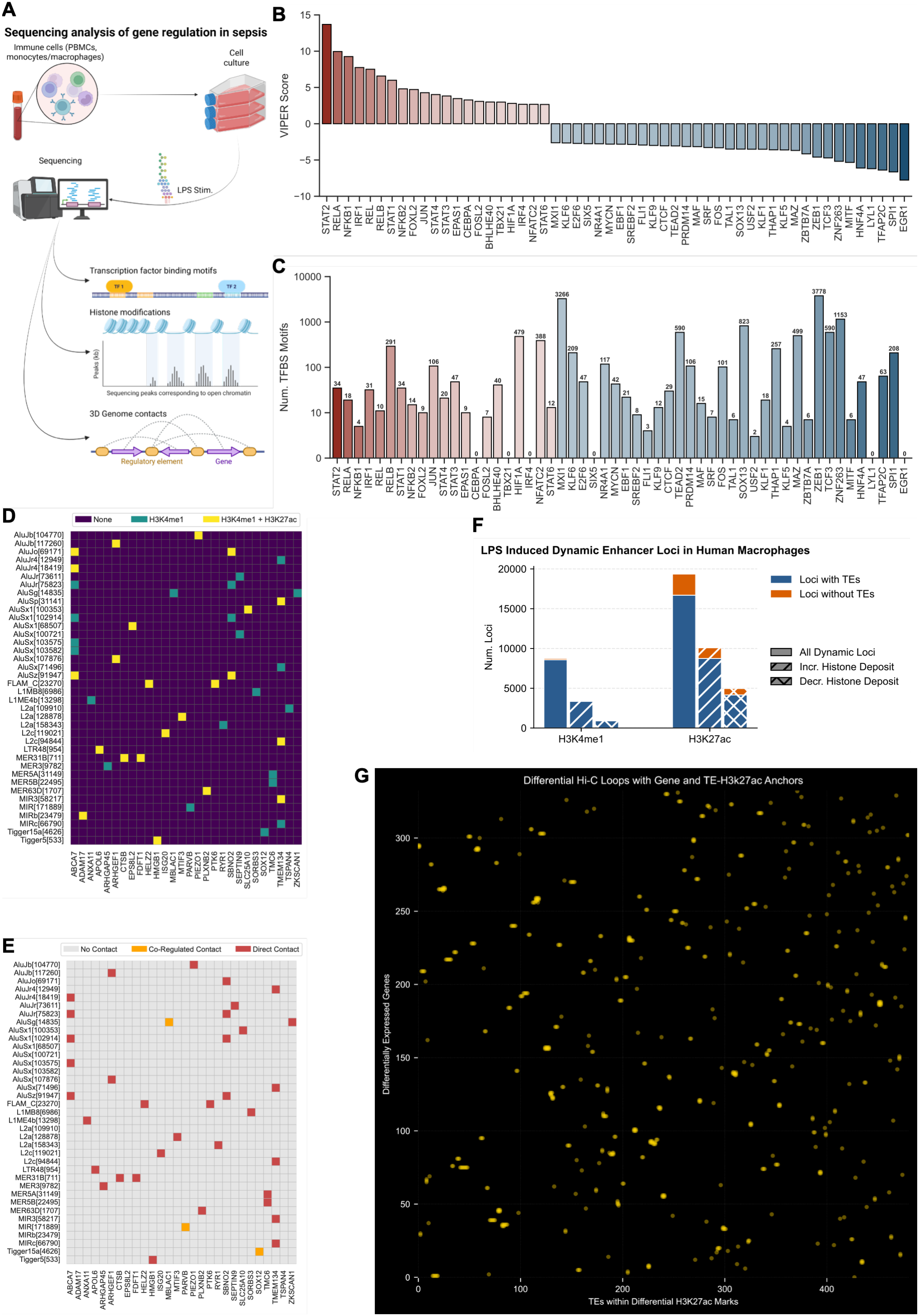
Transposable elements act as regulatory elements in human LPS-stimulated PBMCs. A) Cartoon showing human cells subject to LPS and assessed for TFBS motifs, histone makers, and 3D genome contacts B) Bar plot of VIPER scores for significant transcription factor resulting from comparison between human PBMCs stimulated with LPS versus media. Positive VIPER scores indicate a transcription factor where its positively regulated gene targets have increased activity and negatively regulated gene targets have decreased activity; this infers higher transcription factor activity. Negative VIPER scores indicate a transcription factor where its positively regulated gene targets have decreased activity and negatively regulated gene targets have increased activity; this infers reduced transcription factor activity. C) Bar plot showing, for each transcription factor with significant VIPER-inferred activity, the number of its binding site motifs occurring within differentially expressed transposable element loci. Blue bars correspond to a transcription factor with reduced activity, and red bars correspond to transcription factor with increased activity. D) Heatmap of differentially expressed transposable element loci (rows) and target genes (columns) linked by significant VIPER-inferred transcription factors. A cell is colored when the TE locus and the target gene both contain a binding motif for the same TF, where the TF has significant VIPER activity and the gene is in its regulon. Color indicated the chromatin state of the TE locus: teal, H3K4me1 only (primed enhancer); yellow, H3K4me1 and H3K27ac (active enhancer). E) Heatmap of transcription factors with significant VIPER-inferred activity and differentially expressed target genes, colored by the chromatin contact relationship between each significant target gene and the differentially expressed transposable element locus sharing its binding site motif. Red indicates a direct contact between the transposable element and the target gene. Orange indicates no direct contact, but shared contacts between both loci and one or more common third loci. F) Stacked bar plot of dynamic enhancer loci from Novakovic et al, split by overlap with TEs. Loci are grouped by histone mark (H3K4me1 or H3K27ac) and by direction of change after LPS exposure. Blue segments show TE-overlapping loci, and orange segments show non-TE loci. Total bar height is the full set of dynamic enhancers in each group. Increased Histone Deposit: higher signal in LPS-exposed day 6 macrophages than in RPMI-treated (control) day 6 macrophages. Decreased Histone Deposit: lower signal in LPS-exposed day 6 macrophages than in day 0 monocytes (log fold change < 0), at loci where RPMI-treated day 6 macrophages gained signal relative to day 0 G) Hi-C loops connecting TE-associated H3K27ac peaks to differentially expressed genes. Data are from Reed et al, who stimulated human macrophages with LPS and interferon-gamma. Each row is a differentially expressed gene. Each column is a differential H3K27ac peak that overlaps a TE. A cell is colored when a differential Hi-C loop connects that gene to that peak. Rows and columns are clustered.

To investigate this, we examined gene-TE pairs where (a) expression of both the gene and TE were significantly altered following LPS; (b) the gene and TE were within 100kb of another; (c) the gene was a known target of a VIPER-significant TF through the DoRothEA (A-C) database; and (d) the gene and TE both contained the same VIPER-significant TFBS motif (34). Using Roadmap histone ChIP-seq data from primary human mononuclear cells, we overlapped candidate TEs with H3K4me1 or H3K27ac peaks, which are histone markers characteristic of distal enhancer elements (35). We filtered out TE loci that overlapped H3K4me3 markers, which would suggest the TE was acting within a promoter sequence. We found several genes had TEs with characteristics of primed enhancers (H3K4me1 alone) as well as active enhancers (H3K4me1 & H3K27ac) (Fig. 3d). Next, we investigated, again in human primary mononuclear cells, whether these candidate TE enhancers had Hi-C contacts between their loci and target genes. We found that the vast majority (35/45) of candidate TE enhancers were in direct contact with their target gene locus (Fig. 3e) (36). We investigated the identities of the TF motifs shared between the target gene and candidate TE enhancers, and found that the majority of these TEs were associated with negative VIPER scores, indicating that LPS stimulation resulted in reduced TF activity at the target gene (Supplemental Fig. 3a). Consistent with this result, we found that the majority of target genes (22/28) had a significant decrease in gene expression after LPS stimulation, suggesting that the TEs had pre-existing enhancer relationships with target genes that were modulated or disrupted by LPS (Supplemental Fig. 3b). Examining all differential genes and TEs together demonstrated that 57.9% of genes had a differential TE within 100kb and 12% of those TEs had histone markers consistent with enhancer elements (Supplemental Fig. 3c). These TEs predominantly featured H3K4me1 markers corresponding to primed enhancers (n=470), but a substantial number featured both H3K4me1 and H3K27ac (n=234), suggesting a role as an active enhancer (Supplemental Fig. 3d). Overall, our results suggest a model where multiple TEs act as enhancers to coordinate target gene upregulation by recruiting VIPER-significant TFs; this enhancer activity is disrupted following LPS stimulation, leading to reduced target gene expression.

To further assess whether inflammation directly resulted in TE-mediated gene regulatory effects, we examined data from Novakovic et al., which analyzed histone ChIP-seq data over a time-course of human monocyte-to-macrophage differentiation after LPS stimulation (37). In their study, Novakovic and colleagues identified loci whose histone deposition changed in response to LPS or beta-glucan exposure, and labeled them as dynamic loci. We were interested in determining whether dynamic enhancer loci, identified as having either H3K4me1 or H3K27ac markers in day 6 macrophages following LPS exposure, overlapped with known human transposable element loci. We found that 98% of H3K4me1 and 86% of H3K27ac dynamic loci intersected with coordinates of known TEs (Fig. 3f). These percentages remained consistent for dynamic loci whether the locus gained or lost histone deposition in response to LPS.

While these data are consistent with TE involvement in the regulatory landscape of inflammation, we wanted to assess whether TEs specifically exhibited enhancer-like behavior in inflammation-modulated genes. We looked at data from Reed et al., which examined Hi-C, H3K27ac ChIP-seq, and RNA-seq data from human macrophages stimulated with LPS and interferon-gamma across several time points (38). We inspected differential Hi-C loops and investigated those loops where one anchor was a differential H3K27ac marker and the other a differential gene; we chose this configuration specifically so as to identify loops that could be consistent with distal enhancer activity. In this configuration, we found that all (427/427) differential H3K27ac marks overlapped known TE loci (Fig. 3g). A gene ontology of the 333 genes involved in these differential loops was notable for numerous immune processes including regulation of immune response, response to molecule of bacterial origin, and immune response-activating signaling pathway (Supplemental Fig. 3e). Taken together, these data show that inflammation-induced TEs have hallmarks consistent with regulatory elements acting on inflammation-modulated genes.

### A conserved network of TEs is activated in human sepsis

Human PBMCs activated with LPS have a direct clinical correlate with human sepsis, a leading cause of death worldwide (39,40). Sepsis is a heterogeneous pathology where dysregulated immune regulatory functions are thought to play a significant role in disease outcomes. Given that TEs can be modulated by inflammatory stimulation and may act as regulators of the inflammatory response, we investigated how TE subfamily expression was impacted during human sepsis (Fig. 4a). We collected three independent clinical cohorts that investigated early sepsis (Herwanto), sepsis in elderly individuals (Chen), and sepsis in immunocompromised patients (Cheng) (Supplemental Fig. 4a) (39–41). Of the three datasets, only the Herwanto dataset had non-sepsis healthy individuals as controls. The Chen dataset had SOFA-matched critically ill individuals as controls, and the Cheng dataset had immunocompetent septic patients as controls. To enable comparison across all three cohorts, SITE controls were used for expression analysis in all three studies. Across all clinical sepsis cohorts, TEs showed robust expression changes (Supplemental Fig. 4b). Of the significantly expressed TEs subfamilies, 321 were upregulated and 335 were downregulated and conserved across all clinical cohorts (Fig. 4b). To ensure this conserved set of TE subfamilies did not simply reflect properties unique to the SITE controls, we assessed whether they separated septic patients from controls using the Herwanto dataset. We found that the conserved TE set discriminated Herwanto controls from Herwanto sepsis samples and accounted for the majority of differential TEs in the Herwanto control versus Herwanto sepsis comparison (Supplemental Fig. 4c,d).

**Fig. 4:**
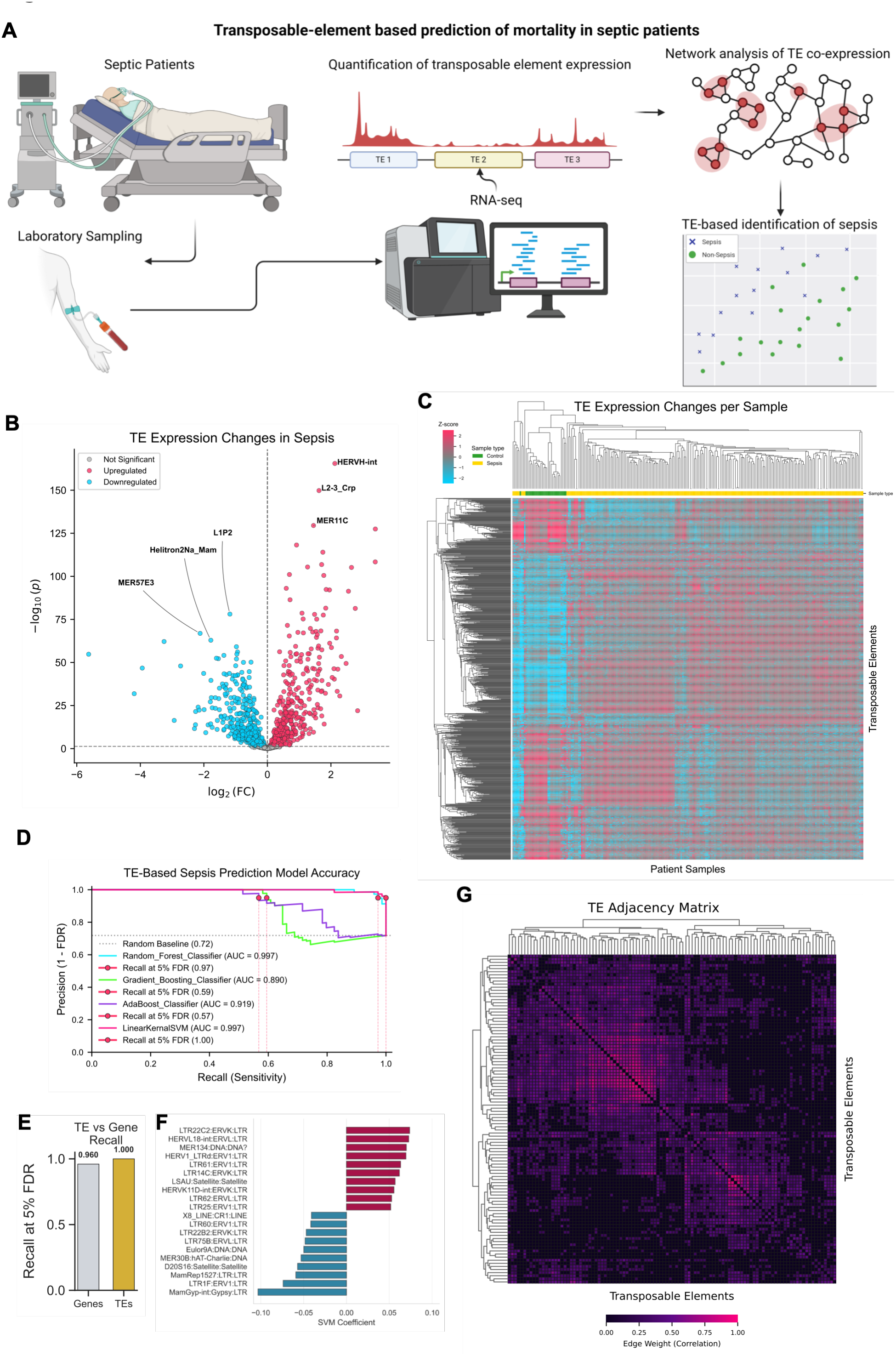
Transposable elements are highly discriminative and predictive of human clinical sepsis. A) Cartoon showing blood samples collected from septic patients being sequenced and assessed for TE levels. A conserved TE-network occurs in human sepsis which is highly predictive of the disease B) Volcano plot of significant differentially expressed transposable element subfamilies across three independent clinical cohorts of human sepsis. Red indicates significant upregulation while blue indicates significant downregulation. C) Heatmap of differentially expressed transposable element subfamilies across samples (columns) from three independent sepsis cohorts and SITE controls. Color indicates row-scaled expression (z-scored), with red above and blue below the subfamily mean. Columns ordered by unsupervised hierarchical clustering. D) Precision-Recall curves of four interpretable machine learning models predicting sepsis samples from healthy controls. The four models were a Random Forest Classifier, a Gradient Boosting Classifier, an AdaBoost Classifier, and a Support Vector Machine with linear kernel. Training and testing were done on the Herwanto clinical sepsis cohort which has septic patients as well as healthy controls. Training data consisted of 90% of the cohort while the remaining 10% was used for testing. The final trained models then predicted sepsis samples from healthy controls using two different validation sets: Chen sepsis with SITE controls and Cheng sepsis with SITE controls. Precision-Recall plot of model performances on the Chen sepsis with SITE controls shown. E) Recall at 5% FDR for the best gene-only and transposable-element-only classifiers discriminating sepsis from healthy controls, evaluated on the held-out Chen sepsis with SITE controls validation set. F) Bar plot of top-performing sepsis prediction model showing support vector machine model coefficients. In aggregate transposable elements are highly predictive of sepsis, however, individually predictive ability is modest. G) Heatmap of the adjacency matrix for a module of transposable element subfamilies upregulated in sepsis relative to controls across all three cohorts (padj < 0.05). Rows and columns are the same subfamilies. Cell color gives the edge weight, the Spearman correlation of subfamily expression across samples, from black (ρ = 0) to magenta (ρ = 1); negative correlations were excluded. Diagonal self-correlations are masked.

Next, we used this conserved set of TE subfamilies to determine whether TEs could broadly discriminate sepsis from non-sepsis samples. We performed hierarchical clustering using the Herwanto, Chen, and Cheng sepsis samples along with SITE controls using only TE subfamilies as features. Sepsis samples clustered distinctly from SITE samples, showing that sepsis samples could be identified using only TE expression (Fig. 4c). To verify the ability of TEs to distinguish between sepsis and control samples, four interpretable machine learning models (Random Forest Classifier, Gradient Boosting Classifier, AdaBoost Classifier, and Support Vector Machine with Linear Kernel) were trained with the conserved TE set using Herwanto controls and sepsis samples as training and testing data (Supplemental Fig. 4g). To validate the generalizability of the trained models, the Chen and Cheng sepsis datasets, with SITE controls, were used as validation datasets which confirmed the ability of TEs to distinguish sepsis from controls (Fig. 4d, Supplemental Fig. 4e). Of the four models, the Random Forest Classifier (Validation AUC = 0.99) and Support Vector Machine (SVM) with Linear Kernel (Validation AUC = 0.99) performed the best. We compared our TE-based models to the same models trained with differentially expressed genes. We showed that TE expression is as discriminative as gene expression in determining whether a sample belonged to a septic or non-septic individual (Fig. 4e). When we investigated the most discriminative features in our two top-performing models, we observed that the LTR subfamily was predominant among the highest feature importance covariates in the Random Forest Classifier and had the largest coefficient values in the SVM with linear kernel (Supplemental Fig. 4f, Fig. 4f). However, while the aggregate predictive performance of TEs was robust, the predictive importance of any individual TE in these models was modest. This suggests that TE predictive ability may follow from a network structure, in which relationships among TE expressions are important.

To investigate whether such a structure was present in human sepsis, we constructed weighted co-expression graphs of TEs and genes; nodes in the graph represented significant TEs and genes in sepsis, while an edge between two nodes represented the Pearson correlation coefficient between the log_2_ fold changes of the two nodes across different conditions (sepsis vs control). In this construction, larger correlation coefficients translated to larger edge weights, resulting in a stronger connection between the nodes. Upregulated and downregulated TEs and genes were analyzed in two separate graphs. Using the Laplacian spectral distance to compare the structural similarities across the Herwanto, Chen, and Cheng sepsis graphs showed that all graphs had distances less than 0.20, indicating high structural similarity across sepsis co-expression graphs and reinforcing the presence of a conserved network of TEs and genes (Supplemental Fig. 4g). While conserved networks were identified in both the upregulated and downregulated graphs, the downregulated network had few TE nodes (Supplemental Fig. 4h). In contrast, the conserved upregulated network was TE-dominant, with the presence of a highly connected TE community structure (Fig. 4g). To assess the ability of this network to predict sepsis, the four interpretable machine learning models were re-trained on the Herwanto dataset with only the upregulated network TEs as features. As before, the models were validated on the Chen and Cheng datasets with SITE controls. Validation data showed that upregulated network TEs accurately discriminated sepsis from non-sepsis controls (Supplemental Fig. 4i). Overall, our data identified a conserved network of TEs that were upregulated across multiple independent human sepsis cohorts and robustly identified sepsis in clinical samples.

### Conserved network TEs enable cell-type-specific transcription factor recruitment in human sepsis

Given the observation that TEs have characteristics of regulatory elements following inflammatory stimulation, we sought to observe this behavior in primary human sepsis samples. We collected blood samples from 7 ICU patients with an admission diagnosis of sepsis, along with three healthy controls, and subjected these samples to single-cell RNA and ATAC sequencing (Fig. 5a). Samples were collected within 24 hours of ICU admission. Of the 7 septic patients sequenced, 6/7 had bacterial sepsis and 1/7 had viral sepsis (Supplemental Table 1). All patients with bacterial sepsis had a positive serum procalcitonin marker, and 5/6 patients had positive blood cultures (Supplemental Table 1). The patient with viral sepsis had a negative procalcitonin but diagnostic testing confirming viral sepsis (Supplemental Table 1). All septic patients had clinical labs indicating a hyper-inflammatory response consistent with early sepsis (Supplemental Table 1). Single-cell RNA-sequencing of patient-sampled PBMCs revealed a multitude of cell types with distinct separations of T-cells, B-cells, and monocytes, confirming the capture of multiple relevant immune cell types (Fig. 5b). We used SCENIC+, a method that deciphers enhancer-driven gene regulatory networks from single-cell joint profiling of chromatin-accessibility and gene expression, to determine which enhancer-driven regulons (eRegulons) were differentially expressed in our human sepsis samples (42).

**Fig. 5:**
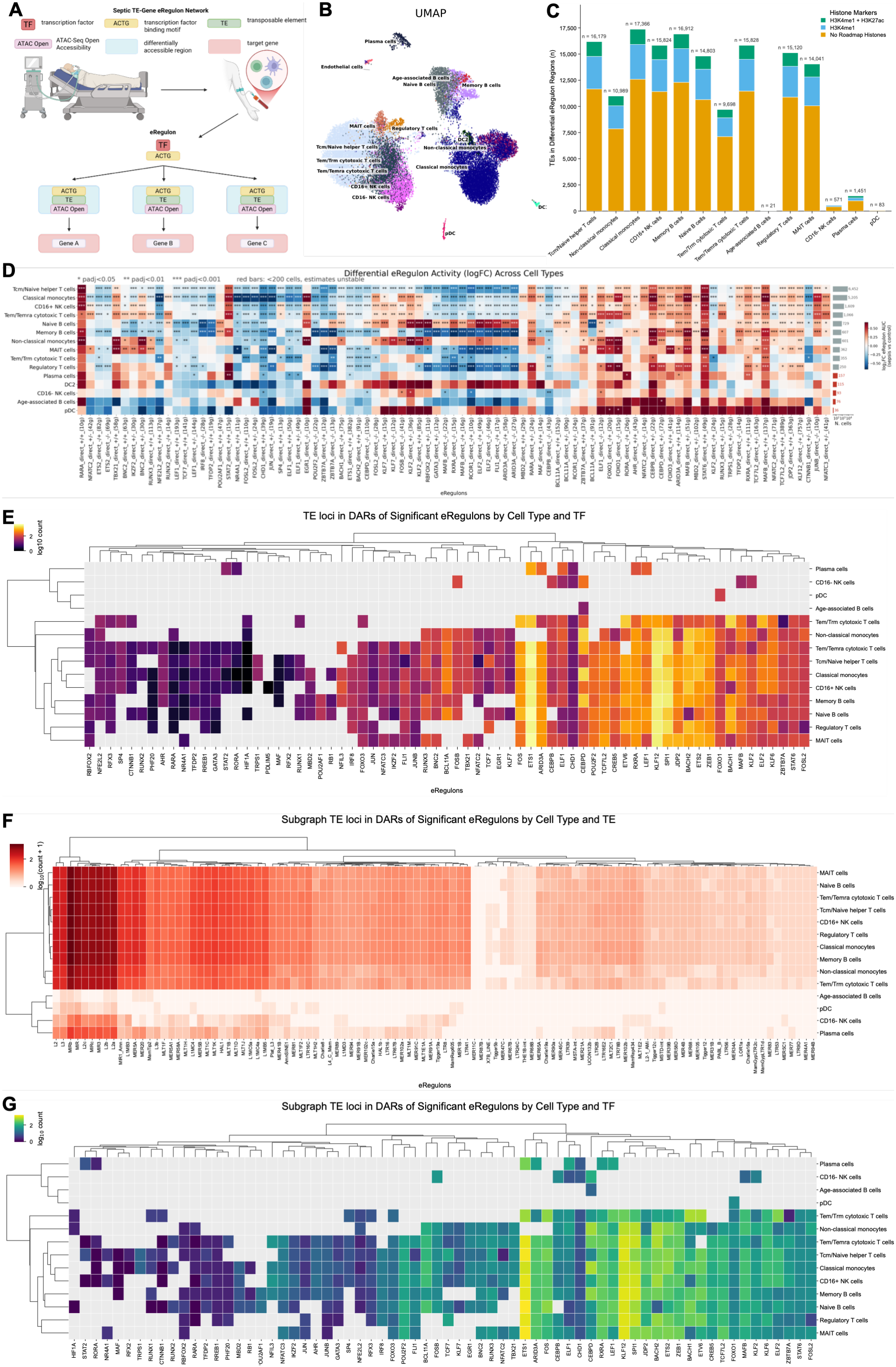
TEs enable cell type specific transcription factor recruitment in human sepsis. A) Cartoon showing clinical sepsis samples taken from SITE ICU patients being assessed for septic TE-gene eRegulons B) UMAP of single-cell RNA samples from seven septic patients admitted to the ICU as well as three healthy controls. C) Bar plot of TE overlap among differentially accessible eRegulon regions by cell type. Each stacked bar shows the number of differentially accessible regions (sepsis vs control) that belong to significant eRegulons in that cell type and overlap a TE. Segments are colored by enhancer-associated histone marks from the Roadmap Epigenomics Project for human primary mononuclear cells. Yellow, no H3K4me1 or H3K27ac; blue, H3K4me1 only (primed enhancer); green, H3K4me1 and H3K27ac (active enhancer). D) Heatmap of differential eRegulon activity between sepsis and control samples across cell types. Rows are cell types and columns are eRegulons that are significant in at least one cell type. Color shows the log2 fold change in eRegulon AUC comparing sepsis to control, with red indicating higher activity in sepsis and blue indicating lower activity. Asterisks mark significant changes: *padj<0.05, **padj<0.01, ***padj<0.001. E) Heatmap of the number of TE loci in differentially accessible regions (DARs) of significant eRegulons by TF and cell type. Rows are cell types and columns are TFs whose eRegulons are significant in at least one cell type. Color shows the number of TE loci overlapping the eRegulon’s DARs in that cell type. Gray cells indicate that the TF’s eRegulon is not significant in that cell type. F) Heatmap of the number of TE loci from the conserved upregulated TE network found in DARs of significant eRegulons by cell type and TE subfamily. Rows are cell types and columns are TE subfamilies in the network. Darker red indicated more TE loci from that subfamily in the cell type’s eRegulon DARs. Rows and columns are clustered. G) Heatmap of the number of TE loci from the conserved upregulated TE-network in differentially accessible regions (DARs) of significant eRegulons by TF and cell type. Rows are cell types and columns are TFs whose eRegulons are significant in at least one cell type. Color shows the number of TE loci overlapping the eRegulon’s DARs in that cell type. Gray cells indicate that the TF’s eRegulon is not significant in that cell type.

We identified 340 eRegulons that were differentially expressed (logFC) between control and sepsis samples (Fig. 5d). These eRegulons implicated numerous inflammatory TFs, including CEBPB/D, JUN, and STAT2. While many eRegulons became more active in sepsis, most showed mixed activity across cell types. For example, we found that the eRegulon KLF2_direct_+/+_(85g), in which KLF2 acts as an enhancer, was highly expressed in patient-sampled monocytes; this regulon has previously been shown to restrain inflammation in sepsis (43). In contrast, the regulon showed decreased expression in T and B cells in our septic patient samples; this downregulation has previously been demonstrated during activation of B- and T-cells in vitro (44).

We next investigated whether human TE loci overlapped differentially accessible regions (DARs) within sepsis-specific eRegulons. Across all cell types, we identified thousands of TE loci that were within eRegulon DARs (TE-DARs) (Fig. 5c). When we compared these TE-DARs with Roadmap histone marker data, we found that the majority of these loci did not overlap with enhancer-specific markers such as H3K4me1 and H3K27ac, suggesting that TE-DARs are used in response to a septic stimulus but not at baseline (Fig. 5c). To better understand how septic TEs corresponded to cell-type-specific TF usage, we quantified the number of TE loci present in septic eRegulon DARs for each TF. We found that the presence of TE-DARs varied across cell types. Still, the quantity of TE-DARs corresponded with the magnitude of the log2FC eRegulon AUC, suggesting that TFs that bind in many eRegulons may be recruited by TEs acting as cis-regulatory elements (Fig. 5e). For example, the transcription factor CEBPD bound many TE-DARs in classical monocytes, nonclassical monocytes, and naïve B cells; these cell types featured correspondingly large sepsis eRegulon uses for that TF. In contrast, CHD1 appeared to bind relatively few TE-DARs; the corresponding eRegulon CHD1_direct_+/+_(39g) showed a concordant uniform decreased utilization across cell types. Taken together, our data demonstrate that TEs constitute a substantial share of the regulatory regions undergirding differential septic eRegulons.

To confirm alignment between our sepsis patient samples and the previous datasets identifying a conserved network of upregulated TE subfamilies in sepsis (hereafter called TE-network), we investigated whether loci belonging to the TE-network were present in sepsis eRegulon DARs within our septic patient data. While we observed some cell-type-specific variation in the number of members of each TE subfamily present in a cell type’s DARs, we found that nearly all TEs that were in the TE-network were also present in DARs across multiple cell types (Fig. 5f). Exceptions to this trend included the TE loci belonging to the subfamilies MER11C and MER87B, which were not present in eRegulon DARs despite being transcriptionally present in bulk RNA-sequencing data from septic patients. Finally, we wanted to determine whether network-TE-DARs preserved the cell-type-specific TF usage patterns observed across all TE-DARs. When we quantified the number of network-TE-DARs that supported each TF in septic eRegulons, we found they closely recapitulated the previously seen cell-type-specific usage patterns of TFs (Fig. 5g). This suggested that the TE-network embeds cell-type-specific information that allows the differentiation between septic and control samples.

### TE-network activity in naïve adaptive immune cells differs between sepsis survivors and mortalities

Next, we assessed whether this TE-network correlated with clinically relevant outcomes in sepsis, such as mortality (Fig. 6a). We examined single-cell RNA-sequencing data from Qiu et al., which investigated single-cell gene expression levels in patients who survived or died from sepsis (45). We assessed both gene and TE expression by constructing a TE-aware human reference genome using CellRanger-TE and replicated sample processing as previously reported by Qiu using CellRanger (46). As in Qiu’s study, sample-aggregated gene-based analysis of cell types showed distinct populations of T cells, B cells, monocytes, and NK cells, as well as a large component of late erythroid and megakaryocyte groupings (Fig. 6b). Furthermore, marker genes characteristic of each cell type confirmed accurate classification of cell types (Fig. 6c). However, when samples were assessed solely on the expression of significant TE subfamilies, no distinct cell type groupings were present (Fig. 6d). Rather, cell populations grouped together in close proximity to one another, suggesting that TE expression at the subfamily level does not delineate cleanly by cell type. Similarly, examining marker TE expression across cell types demonstrated that the LTR family of TEs had some ability to define cell types, whereas the LINE and SINE families were broadly expressed across cell types (Fig. 6e).

**Fig. 6:**
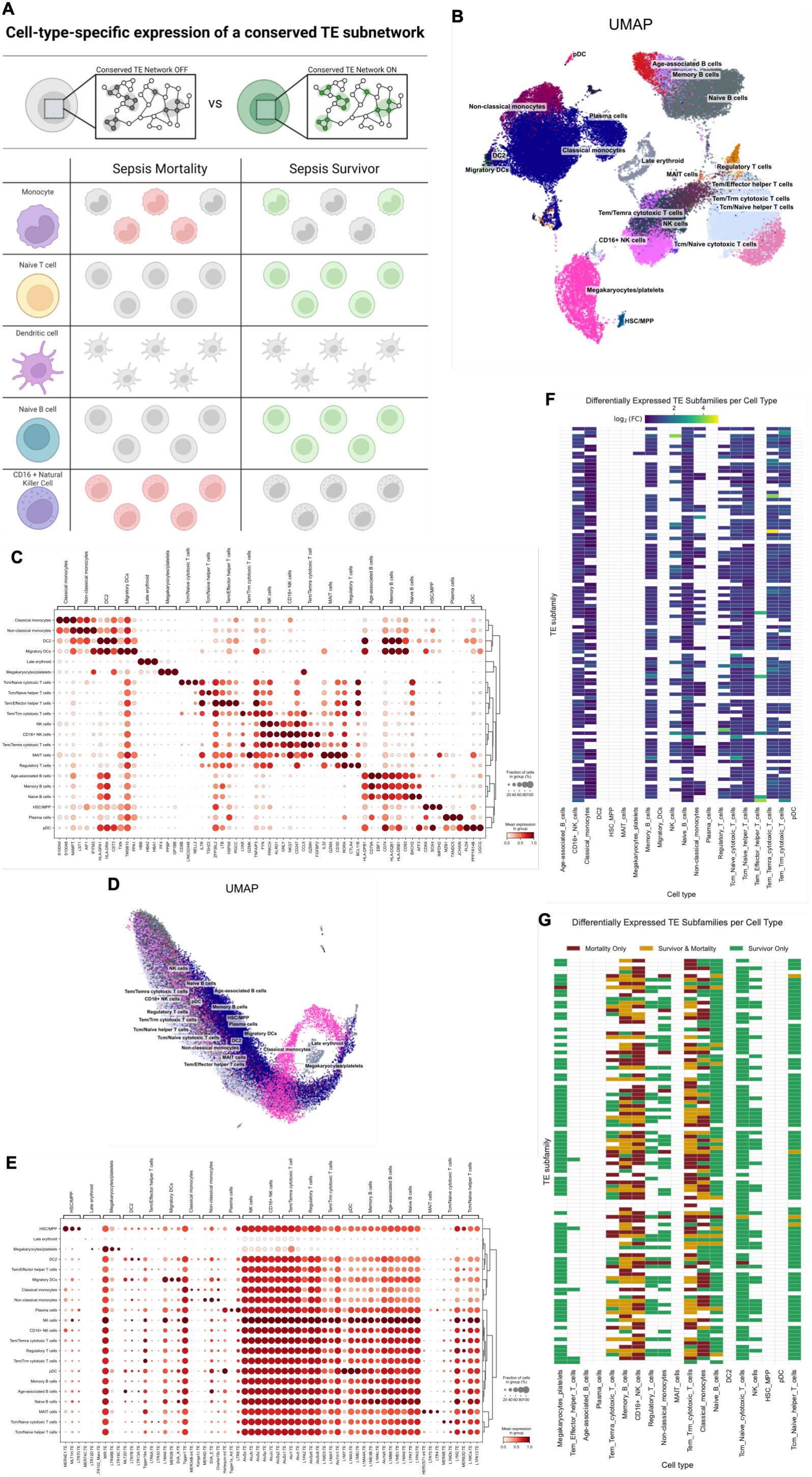
Conserved TE-network has differential cell type activity in lethal sepsis. A) Cartoon showing presence of TE-network in specific cell type populations as a function of sepsis survival versus mortality. B) UMAP of human PBMCs derived from healthy controls and patients suffering from clinical sepsis. UMAP uses genes as features. C) Dotplot of genes across PBMC cell types. Dot sizes indicate the fraction of cells in each group expressing the gene and the color indicated the mean expression. D) UMAP of human PBMCs derived from healthy controls and patients suffering from clinical sepsis using only transposable element subfamilies as features. E) Dotplot of TE subfamilies across PBMC cell types. Cellular identity confirmed with cell surface markers but dot plot produced using only TE subfamilies. Dot sizes indicate the fraction of cells in each group expressing the TE subfamily and the color indicated the mean expression. F) Heatmap showing differential expression of TE subfamilies from the conserved upregulated TE-network across cell types (sepsis vs. control). Rows are TE subfamilies in the network and columns are cell types. Color shows the log2 fold change for each subfamily in each cell type. Only significant changes (padj <= 0.05) are colored; non-significant cells are white. G) Heatmap of differential expression of TE subfamilies from the conserved upregulated TE-network across cell types, stratified by sepsis outcome. Survivors and non-survivors were each compared with controls. Rows are TE subfamilies in the network and columns are cell types. Color indicates which comparisons were significant (padj <= 0.05); green, survivors only; red, non-survivors only; yellow, both. White cells were not significant in either comparison.

When we assessed differential TE subfamily expression between healthy and septic individuals, we found that every component of the TE-network was present in at least one cell type (Fig. 6f). However, some cell types had no significant expression of the TE-network. When we specifically assessed sepsis survivors, we observed that the TE-network was primarily present in naïve adaptive immune cell types, particularly in naïve cytotoxic and helper T cells as well as naïve B cells (Supplemental Fig. 5a). In contrast, when we examined sepsis mortalities, we observed the transcriptional absence of the TE-network in these same cell types (Supplemental Fig. 5b). Rather, the TE-network was predominantly present in terminally differentiated immune cells, including: CD16+ NK cells, TEM/TRM cytotoxic T cells, and memory B cells. Comparing sepsis survivors with those who died showed that transcriptional activation of the TE-network was differentially present across multiple cell types, primarily depending on whether a patient survived or died from sepsis (Fig. 6g). Specifically, the TE-network was transcriptionally absent in megakaryocytes, naïve B cells, naïve helper T cells, and naïve cytotoxic T cells in sepsis mortalities. These data support the hypothesis that the presence of the TE-network in naïve adaptive immune cells may play a protective role in sepsis.

## Discussion

Our findings establish transposable elements as key immune regulators in human sepsis. Sepsis is a heterogeneous pathology where the mechanisms underlying its lethal immune dysregulation are incompletely understood. While disrupted inflammatory gene pathways have long been described in sepsis, the role that noncoding features, such as transposable elements, play in this pathology is poorly understood. This study establishes that TEs play a regulatory role in sepsis by facilitating TF binding to sepsis-induced genes. In addition, we have found that a conserved network of TEs is activated in human sepsis and that this network has cell-type specificity that may correlate with clinical outcomes.

These findings establish a conserved, non-gene-based transcriptional signature of sepsis: TE expression alone separated septic patients from controls and identified sepsis with the same accuracy as protein-coding genes. This TE signature was observed across five independent clinical cohorts (Herwanto, Chen, Cheng, SITE, Qiu) and appears to reflect an underlying regulatory structure in human sepsis as evidenced by the network’s ability to recapitulate TF usage across cell types in primary human sepsis samples. We speculate that this TE-network helps regulate the immune response in a manner that dampens ongoing hyperinflammatory activity in sepsis. This speculation is supported by the observation that the transcriptional absence of this network from adaptive immune cell types in human sepsis corresponded with mortality. While sepsis is a dysregulated host response to infection, death from sepsis usually arises from intractable end-organ failure following inflammatory insult to these tissues. The mechanism by which this occurs is not well defined, but it is possible that a regulatory failure to short-circuit or limit inflammation in naïve cell types could contribute.

A key conceptual advance of this study is that it clarifies the relationship between inflammation and TE activity. TE dysregulation is seen across many inflammatory pathologies, most notably cancer and neurodegenerative diseases. However, the balance between TEs that trigger inflammation, and those that are responsive to inflammation, is difficult to discern. This tension is also seen in aging, where TE de-repression appears to increase with advancing age. However, aging is influenced by many factors, including inflammation. Many healthy older adults have elevated levels of subclinical inflammation, which could allow studies of aging to conclude that TE expression increases with age. In our study, we directly tested the relationship between age and inflammation with respect to TE expression. We showed that when inflammatory background is controlled between young and aged, TE de-repression is modest. However, when inflammatory status differs between young and aged, TE expression increases. To directly assess whether inflammation alone was sufficient to induce TE expression, we stimulated primary human PBMCs with LPS at varying doses and durations. We saw that TE expression followed both a dose and duration-dependency. Interestingly, the specific TE loci activated by LPS changed with both dose and duration, suggesting that TE responses are shaped by the conditions of inflammation and that TEs may act as tunable regulatory elements.

Supporting the hypothesis that TEs act as inflammatory regulators is the observation that TE loci that were upregulated under either dose or duration conditions had significantly more TFBS motifs than downregulated loci. When we investigated this finding further across three independent datasets, we found that TE loci broadly functioned as distal regulatory elements for genes whose expression was significantly modulated by inflammation. These included findings showing that TEs gained histone markers characteristic of enhancers as a direct response to inflammation, as well as chromatin capture results showing that TEs with enhancer markers were brought into direct contact with target genes. Our study establishes that inflammation itself, independent of underlying pathology, acts as a potent driver of TE recruitment as regulatory elements. Although the role of TEs likely varies with the cause, duration, and intensity of inflammation, our data suggest that in human sepsis, TEs may form part of a regulatory response that restrains ongoing inflammation, thereby limiting end-organ damage and mortality.

A limitation of our study is that our assessment of TE dynamics focuses primarily on early sepsis (within the first 24-48 hours), and TE behavior may change as sepsis course progresses. Our analysis of mortality is limited to a small cohort; validation in larger, well-characterized cohorts is required. Additionally, we did not assess other outcomes outside of mortality; however, TEs may serve as a marker for various forms of critical illness insults such as acute kidney injury or delirium.

In summary, this study demonstrates the role of TEs in regulating septic inflammation. Concretely, we show that during human sepsis, a conserved network of TEs becomes upregulated and facilitiates TF recruitment to inflammation-modulated genes. Altogether, this study establishes a regulatory role for inflammation-induced TEs in human sepsis and suggests that TE activation in sepsis may counteract maladaptive inflammatory pathways in critically ill septic patients.

## Materials and Methods

### Enrollment of SITE Control and Sepsis Participants

Peripheral blood was collected from healthy individuals and critically ill septic patients at the University of California, San Francisco (UCSF) Parnassus campus after signed informed consent and enrollment into the SITE Trial (NCT06809868). The trial is conducted under the approval of the UCSF Institutional Review Board (IRB: 23-39420). To be eligible for enrollment as a healthy control, participants underwent a clinical interview and exam by a licensed physician to rule out inflammatory conditions. Participants needed to be 45 years of age or younger or 65 years of age or older. Participants could not be on immunosuppression for organ transplantation or receiving CAR-T therapy. Healthy individuals had blood collected into clinical laboratory vacutainers and in a PAXgene tube for bulk RNA sequencing. Blood specimens were assayed for the following clinical inflammatory factors: procalcitonin, erythrocyte sedimentation rate (ESR), anti-nuclear antibody (ANA), C-reactive protein (CRP), white blood cell count (WBC), and platelet levels by the UCSF clinical laboratory. To be eligible for enrollment as a septic patient, participants needed to be identified as having sepsis by an intensive care physician within 24 hours of ICU admission, have a SOFA score of at least 2, be over 18 years of age, not be blood transfusion dependent, and not be on CAR-T therapy or organ transplantation immunosuppression.

### Bulk RNA-Sequencing Sample Preparation and Processing for Primary Human PBMCs

Human primary PBMCs were collected into PAXgene tubes and stored at -80 °C for at least 48 hours after collection. For SITE healthy controls, RNA extraction and bulk RNA sequencing were conducted by the UCSF Genomics CoLab. For the LPS stimulation experiment, RNA extraction and sequencing of PBMCs from a healthy, non-inflamed male donor were performed by Novogene USA. Sequencing was done using a paired-end reads paradigm on Illumina sequencers.

### RNA Sequencing Read Alignment

Bulk RNA sequencing files were processed using fastp (version 1.0.1) which performed adapter trimming and filtered low-quality reads (47). The resulting reads were aligned to the hg38 assembly of the human genome using the STAR aligner (48). To enable the quantification of transposable elements the STAR aligner was run with the following parameters *star –outSAMtype BAM sortedByCoordinate –runMode alignReads –outFilterMultimapNmax 1000 –outFilterMismatchNmax 3 –outMultimapperOrder Random –winAnchorMultimapNmax 1000 –alignEndsType EndToEnd –alignIntronMax 1 –alignMatesGapMax 350*.

### Transposable Element and Gene Expression Quantification

Transposable element and gene expression from bulk RNA-sequencing were quantified using TECount from the TEtranscripts package (version 2.2.3) (29). TECount was run on sorted BAM files with the following parameters (TECount -b {BAM} --GTF {gencode.v38.annotation.gtf} --TE {GRCh38_GENCODE_rmsk_TE.gtf} --sortByPos). The output of TECount is a two-column file with genomic feature names (Ensembl ID or transposable element subfamily:family:class) in the first column and reads in the second column. A count matrix was constructed from the TECount output files where the rows in the dataframe corresponded to genes and transposable elements, and the columns corresponded to read counts from individual sample files (i.e., sepsis sample n). As transposable elements are represented at the subfamily level, the count matrix was divided into a count matrix for genes and a count matrix for transposable elements to ensure appropriate multiple hypothesis testing correction for gene and transposable element differential expression. To be considered for differential expression, a given gene and transposable element needed to have greater than 2 reads across samples and at least 10 samples with at least 10 reads. Differential expression analysis was performed on the gene and transposable element count matrices using pydeseq2 (version 0.5.2) (49). Genes and transposable elements were deemed significant if they had an adjusted p-value (q-value) less than or equal to 0.05.

### Gene Set Enrichment Analysis and Senescence Inflammatory Signature

Gene set enrichment analysis (GSEA) was conducted on q-value-significant genes from the SITE and Morandini old and young cohorts. GSEA analysis was done using the Python library *gseaplot* (version 1.1.8). The gene set used to identify inflammatory response in the SITE and Morandini cohorts was *GO Biological Process 2025*. To quantify senescence gene signatures between SITE and Morandini old and young cohorts, the method and gene sets previously reported in Tsai et al. were used (27). Samples were processed through *singscore* (version 1.22.0) to calculate their gene set enrichment scores (50,51). The score distributions were then plotted as density plots. Differences between young and aged gene set enrichment score distributions were calculated using a 2-sided Kolmogorov-Smirnov test. Significance was assessed as having a p-value below 0.05.

### Primary Human PBMC Stimulation with LPS

Human PBMCs were isolated from whole blood collected into BD Vacutainer™ Glass Mononuclear Cell Preparation tubes (Fisher Scientific, Hampton, NH). Samples were centrifuged at 1600 × g for 25 minutes. The mononuclear cell layer was carefully transferred to a 50 mL Falcon tube. PBS was added to bring the total volume to 15 mL, and cells were collected by centrifugation at 300 × g for 15 minutes. The cell pellet was resuspended in 2 mL red blood cell lysis buffer and incubated at room temperature for 10 minutes. Following incubation, 10 mL PBS was added, and cells were centrifuged at 300 × g for 10 minutes. The resulting pellet was resuspended in 10 mL of PBS containing 2% FBS in PBS and centrifuged again at 300 × g for 10 minutes to remove platelets. Finally, cells were washed once with 10 mL PBMC culture medium consisting of RPMI GlutaMAX Supplement (Life Technologies Corporation, Carlsbad, CA) supplemented with 10% FBS and penicillin/streptomycin. PBMCs (1 × 10⁶ cells per well) were seeded into 24-well ultra-low attachment plates in 1 mL of culture medium. Cells were treated with low-dose (1 ng/mL) or high-dose (1000 ng/mL) LPS (Sigma-Aldrich, St. Louis, MO) for 2 or 24 h. Following treatment, supernatants were collected for measurement of IL-6, IL-8, IL-10, and TNF-α using DuoSet ELISA kits (R&D Systems, Minneapolis, MN). Cells were then collected, centrifuged at 300 × g for 10 minutes, and washed once with 1 mL PBS. Cell pellets were resuspended in 400 µL of 1× Zymo RNA/DNA Shield and stored at −20°C until RNA isolation using the Zymo Quick-RNA™ MiniPrep Kit (Zymo Research, Irvine, CA). ELISA data were analyzed using two-tailed Mann–Whitney U tests. A p-value < 0.05 was considered statistically significant.

### Locus-Specific Quantification of Transposable Elements

Genomic locus-specific quantification of transposable elements was conducted using the Telescope (version 1.0.3) software. The input for Telescope is a bulk RNA-sequencing BAM file. The Telescope command for a given BAM file was *Telescope assign {BAM file} {TE annotation gtf} –outdir {output directory} –attribute locus*. The output of Telescope is a file consisting of transposable element locus-specific expression for a given input file. To enable differential expression across BAM files, a script was written to create count files consisting of locus-specific transposable elements that were expressed in all samples. The resulting count files were used to construct a count matrix of locus-specific transposable elements, which was then used for differential expression analysis using pydeseq2.

### Transcription Factor Binding Site Motif Identification

Position frequency matrices (PFM) were obtained from JASPAR, specifically the core non-redundant vertebrate set. The coordinates of significantly expressed locus-specific transposable elements were used to extract their genomic sequences. These sequences were used to generate a FASTA file, which was then scanned for transcription factor binding site motifs using the Motif Occurrence Detection Suite (MOODS) (version 1.9.4), where motifs were defined by JASPAR core PFM files.

### Transposable Element Unsupervised and Supervised Machine Learning

Hierarchical clustering with heatmap generation was conducted using *Seaborn* (version 0.13.2). Prior to hierarchical clustering, SITE controls were combined with Herwanto, Chen, or Cheng sepsis datasets to form count matrices. Of these three human sepsis datasets, only Herwanto had non-septic individuals as controls. To allow comparison with a standard control group, that had minimal a priori transposable element differential expression, SITE controls were used as the control group for the three sepsis datasets. The resulting count matrix had columns normalized by size factors, and rows were converted to z-scores of expression log fold change. The normalized matrix was used for hierarchical clustering of non-septic and septic samples. Supervised learning was conducted using four interpretable machine learning models. Interpretable machine learning models allow for the determination of how important individual variables are to the model’s final prediction. The models that were selected were Random Forest Classifier, Gradient Boosting Classifier, AdaBoost Classifier, and a Support Vector Machine with linear kernel. Model development was done using Scikit (version 1.7.2). The development paradigm used the Herwanto dataset for initial training and testing. Herwanto healthy and septic individuals represented the two classes that were being predicted by the four models. After filtering out low variance rows the Herwanto data had a 90:10 training:test split. Testing data was never exposed in training. A random seed of 42 was set. Performance of the trained models was assessed by computing the area under the curve (AUC) of Precision-Recall Curves. The trained models were validated using the Chen and Cheng datasets with SITE controls. The models never saw validation datasets during training or testing.

### Graph and Subgraph Determination

Weighted co-expression graphs, and their associated adjacency matrices, were computed from transposable elements and genes size-factor normalized, z-score-transformed, count matrices of Herwanto, Chen, and Cheng data with SITE controls, using PyWGCNA (52). These count matrices contained only q-value significant transposable elements or genes. The initial count matrix was split into two matrices consisting of one matrix containing genomic elements that were significantly upregulated and another matrix containing genomic elements that were significantly downregulated. This partition was done to identify graphs consisting of upregulated and downregulated genomic features. Dissimilarity among graphs was computed using Laplacian spectral distances using the graph’s respective adjacency matrices. Spectral distances below 0.20 were taken as indicating that two graphs were similar. Subgraphs were identified by exhaustively evaluating conserved node-edge pairings that were present in the Herwanto, Chen, and Cheng weighted co-expression graph objects. To be part of a subgraph, node-edge pairings had to be identically present across all three graphs.

### Single-Cell RNA Sequencing Processing and Analysis

The software CellRanger-TE was used to construct a transposable-element-aware human reference genome for CellRanger. Subsequently, as reported in Qiu et al., the CellRanger software was used for sample de-multiplexing, barcode processing, and single-cell 5’ unique molecular identifier counting. The following quality control metrics were applied to all samples: maximal percentage of mitochondrial gene reads: 20%, minimal genes expressed per cell: 200, maximum genes expressed per cell 6000, minimum number of cell-expressing genes: 3, minimum UMI counts: 1000. A total of 59,913 cells passed quality control filtering. Doublet filtering and count normalization was done with *Scanpy* (version 1.11.5) (53). Cell type annotation was done using Celltypist (version 1.7.1) with majority voting using the model: Immune_All_Low.pkl (54). Differential expression between cell types across conditions was assessed using the Scanpy function rank_gene_groups, with non-septic samples serving as the control condition and septic samples serving as the experimental condition. Highly variable genes were determined with the Scanpy function highly_variable_genes(flavor=’seurat_v3). UMAP plots were created using the Scanpy function umap and were colored and labeled according to Celltypist predicted cell type.

### Single-Cell RNA and ATAC Multiomic Sequencing and Analysis

Human PBMCs were isolated from whole blood collected from patients with clinically confirmed sepsis and admitted to the intensive care units at the University of California, San Francisco Parnassus campus. As with *Primary Human PBMC Stimulation with LPS,* cells were isolated from BD Vacutainer™ Glass Mononuclear Cell Preparation tubes and processessed to a cellular pellet, which was stored for 24 hours at -80 °C before being transferred to liquid nitrogen storage. RNA extraction and multiome-sequencing of septic and control PBMCs were performed by Novogene USA. Sequencing was done using a paired-end reads paradigm on Illumina sequencers. Multiome data were processed using CellRanger ARC software using 30 cores and 150Gb of memory. To allow for processing by SCENIC+ preprocessing of single-cell RNA and ATAC data followed the requirements prescribed by SCENIC+ (https://scenicplus.readthedocs.io/en/latest/tutorials.html). Concretely, preprocessing of single-cell RNA-Sequencing data used the following quality control metrics: maximal percentage of mitochondrial gene reads: 20%, minimal genes expressed per cell: 200, maximum genes expressed per cell 6000, minimum amount of cells expressing gene: 3, minimum UMI counts: 1000. Doublet filtering and count normalization was done with *Scanpy* (version 1.11.5) (53). Cell type annotation was performed using Celltypist (version 1.7.1) majority voting using the model Immune_All_Low.pkl (54). Proprocessing of single-cell ATAC-Sequencing data used MACS for peak calling with peak half-width value of 250. SCENIC+ was used to process the resulting h5 expression files and ATAC fragment files using 80 cores to determine sepsis eRegulons that were used for further analysis by customized scripts.

## Acknowledgements

The authors express their deep gratitude to Drs. Michael Matthay (UCSF), Manuel Pardo (UCSF), Jimmy Castellanos (Cornell), Dustin Griesemer (MGB), and Susan Carpenter (UCSC) for their assessments of our manuscript. We thank Dr. Joana Vidigal (NIH) for useful discussion. We thank the clinical staff of the UCSF Department of Anesthesia and Perioperative Care for their support of departmental research.

## Author Contributions

Conceptualization: ARP, JH

Methodology: ARP, AXM, JH

Investigation: ARP, OM, AXM, FX, CV, EL, GP, AD, NH, EW, GC

Visualization: ARP, AXM

Funding Acquisition: ARP, JH

Project Administration: ARP, OM, JH

Supervision: ARP, OM, JH

Writing: All authors.

## Data and materials availability

All data are available in the main text or the supplementary materials. All materials used or created in this study are either commercially available or shareable upon request to ARP.

## List of Supplementary Materials

## Materials and Methods

Fig. S1 to S5

Table S1

Supplemental Document 1

