## Supplemental Figures, Table, and Document for "A network of transposable elements regulates the inflammatory response in human sepsis"

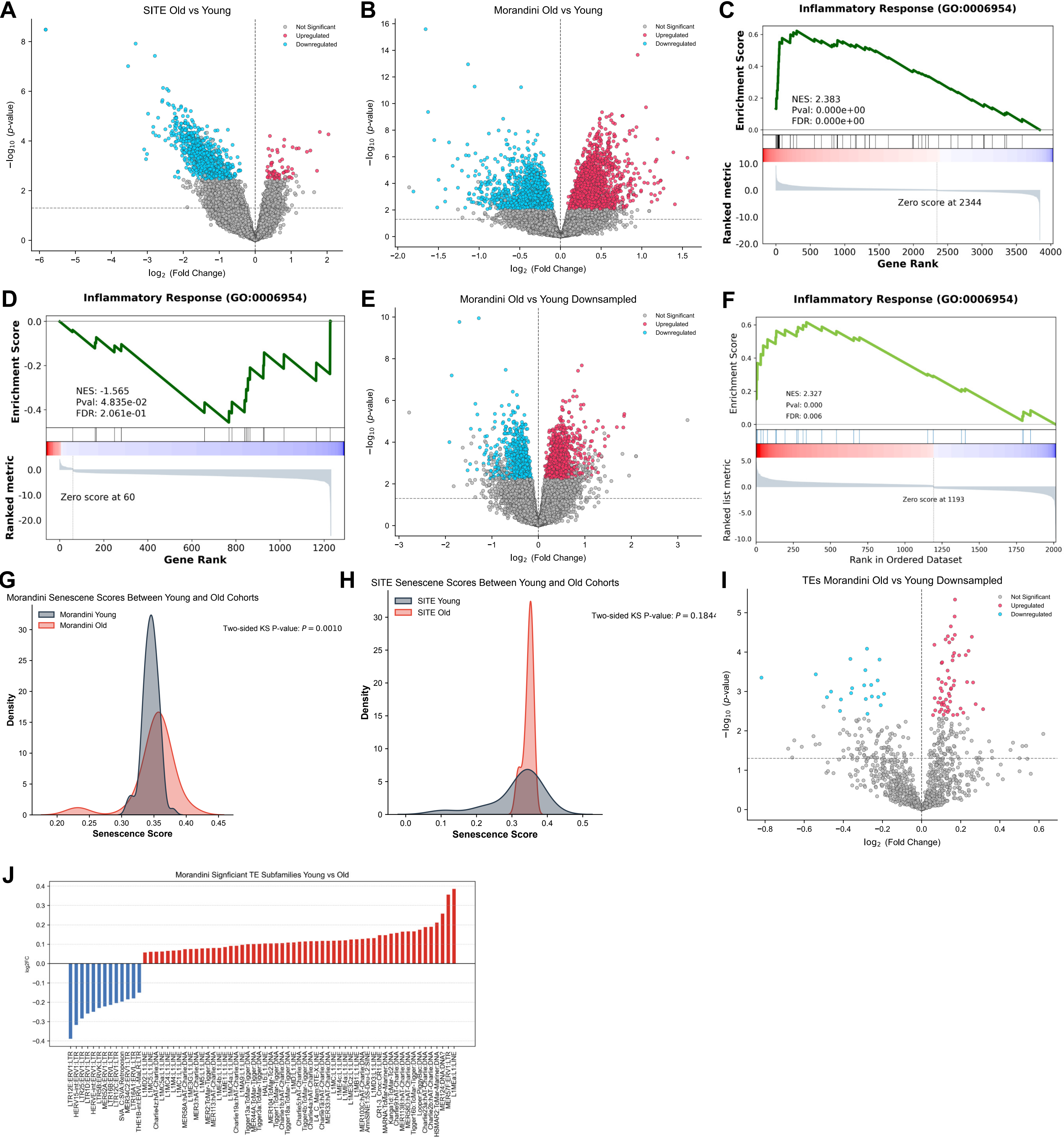

A
SITE Old vs Young
Not Significant
Upregulated
Downregulated
$-\log_{10}$ ($p$-value)
0 2 4 6 8
−6 −5 −4 −3 −2 −1 0 1 2
$\log_2$ (Fold Change)
B
Morandini Old vs Young
Not Significant
Upregulated
Downregulated
$-\log_{10}$ ($p$-value)
0 2 4 6 8 10 12 14 16
−2.0 −1.5 −1.0 −0.5 0.0 0.5 1.0 1.5
$\log_2$ (Fold Change)
C
Inflammatory Response (GO:0006954)
Enrichment Score
0.6 0.4 0.2 0.0
NES: 2.383
Pval: 0.000e+00
FDR: 0.000e+00
Ranked metric
10.0 0.0 -10.0 -20.0
Zero score at 2344
0 500 1000 1500 2000 2500 3000 3500 4000
Gene Rank
D
Inflammatory Response (GO:0006954)
Enrichment Score
0.0 -0.2 -0.4
NES: -1.565
Pval: 4.835e-02
FDR: 2.061e-01
Ranked metric
0.0 -10.0 -20.0
Zero score at 60
0 200 400 600 800 1000 1200
Gene Rank
E
Morandini Old vs Young Downsampled
Not Significant
Upregulated
Downregulated
$-\log_{10}$ ($p$-value)
0 2 4 6 8 10
−3 −2 −1 0 1 2 3
$\log_2$ (Fold Change)
F
Inflammatory Response (GO:0006954)
Enrichment Score
0.6 0.4 0.2 0.0
NES: 2.327
Pval: 0.000
FDR: 0.006
Ranked list metric
5.0 0.0 -5.0 -10.0
Zero score at 1193
0 250 500 750 1000 1250 1500 1750 2000
Rank in Ordered Dataset
G
Morandini Senescene Scores Between Young and Old Cohorts
Morandini Young
Morandini Old
Two-sided KS P-value: $P = 0.0010$
Density
0 5 10 15 20 25 30
0.20 0.25 0.30 0.35 0.40 0.45
Senescence Score
H
SITE Senescene Scores Between Young and Old Cohorts
SITE Young
SITE Old
Two-sided KS P-value: $P = 0.1844$
Density
0 5 10 15 20 25 30
0.0 0.1 0.2 0.3 0.4 0.5
Senescence Score
I
TEs Morandini Old vs Young Downsampled
Not Significant
Upregulated
Downregulated
$-\log_{10}$ ($p$-value)
0 1 2 3 4 5
−0.8 −0.6 −0.4 −0.2 0.0 0.2 0.4 0.6
$\log_2$ (Fold Change)
J
Morandini Signficiant TE Subfamilies Young vs Old
log2FC
0.4 0.3 0.2 0.1 0.0 −0.1 −0.2 −0.3 −0.4
LTR12E:ERV1:LTR
HERV15-int:ERV1:LTR
LTR25:ERV1:LTR
LTR1D:ERV1:LTR
HERVE-int:ERV1:LTR
LTR5B:ERVK:LTR
MER52A:ERV1:LTR
LTR16B:ERVL:LTR
LTR12C:ERV1:LTR
SVA_C:SVA:Retroposon
MER34C2:ERV1:LTR
LTR16A1:ERVL:LTR
THE1B-int:ERVL-MaLR:LTR
L1MD2:L1:LINE
L1MC5:L1:LINE
Charlie4z:hAT-Charlie:DNA
L1MC5a:L1:LINE
L1MC4:L1:LINE
L1M4:L1:LINE
L1MC1:L1:LINE
MER58A:hAT-Charlie:DNA
L1ME3G:L1:LINE
MER3:hAT-Charlie:DNA
L1M5:L1:LINE
MER2:TcMar-Tigger:DNA
MER113:hAT-Charlie:DNA
L1ME4b:L1:LINE
L1ME1:L1:LINE
L1MC4a:L1:LINE
Charlie19a:hAT-Charlie:DNA
L1MA9:L1:LINE
Tigger13a:TcMar-Tigger:DNA
MER44A:TcMar-Tigger:DNA
Tigger3a:TcMar-Tigger:DNA
HAL1b:L1:LINE
MER104:TcMar-Tc2:DNA
Tigger1:TcMar-Tigger:DNA
Charlie1b:hAT-Charlie:DNA
Tigger18a:TcMar-Tigger:DNA
L1MD:L1:LINE
Charlie5:hAT-Charlie:DNA
Tigger4b:TcMar-Tigger:DNA
Charlie4a:hAT-Charlie:DNA
L4_C_Mam:RTE-X:LINE
Charlie1a:hAT-Charlie:DNA
MER33:hAT-Charlie:DNA
L1MC:L1:LINE
L1ME4c:L1:LINE
L1ME4a:L1:LINE
L1ME3Cz:L1:LINE
L1MB1:L1:LINE
MER103C:hAT-Charlie:DNA
AmnSINE1:5S-Deu-L2:SINE
L1MD3:L1:LINE
CR1-3_Croc:CR1:LINE
MARNA:TcMar-Mariner:DNA
Kanga1d:TcMar-Tc2:DNA
Charlie9:hAT-Charlie:DNA
MER113B:hAT-Charlie:DNA
MER58D:hAT-Charlie:DNA
Tigger16b:TcMar-Tigger:DNA
Looper:PiggyBac:DNA
Charlie23a:hAT-Charlie:DNA
Charlie2b:hAT-Charlie:DNA
HSMAR2:TcMar-Mariner:DNA
MER124:DNA:DNA?
MER57F:ERV1:LTR
L1MEa:L1:LINE

**Supplemental Figure 1:** A) Volcano plot showing significant genes resulting from comparison of the SITE young cohort with the SITE old cohort. Significant genes shown in blue if downregulated or red if upregulated. Significance determined by q-value $< 0.05$ with dots plotted with respect to p-values. B) Volcano plot showing significant genes resulting from comparison of Morandini young and old cohorts. C) Gene set enrichment analysis showing significant inflammatory response from differential genes from the comparison Morandini young versus old D) Gene set enrichment analysis showing non-significant inflammatory response from differential genes from the comparison SITE young versus old E) Volcano plot of Morandini significant genes after downsampling (young = 15, old = 18) from young versus old comparison. F) GSEA plot of inflammatory response from Morandini young and old comparison differentially expressed genes after downsampling Morandini young cohort to 15 individuals. G) Density plot showing senescence signal between Morandini young and old cohorts. Significance assessed with two-sided Kolmorogorov-Smirnov test. H) Density plot showing senescence signal between SITE young and old cohorts. Significance assessed with two-sided Kolmorogorov-Smirnov test. I) Volcano plot showing significant TE subfamilies from comparison of Morandini old and young cohorts after downsampling Morandini young cohort to 15 individuals. J) Barplot showing significant differentially expressed TE subfamilies resulting from Morandini young and old comparison.

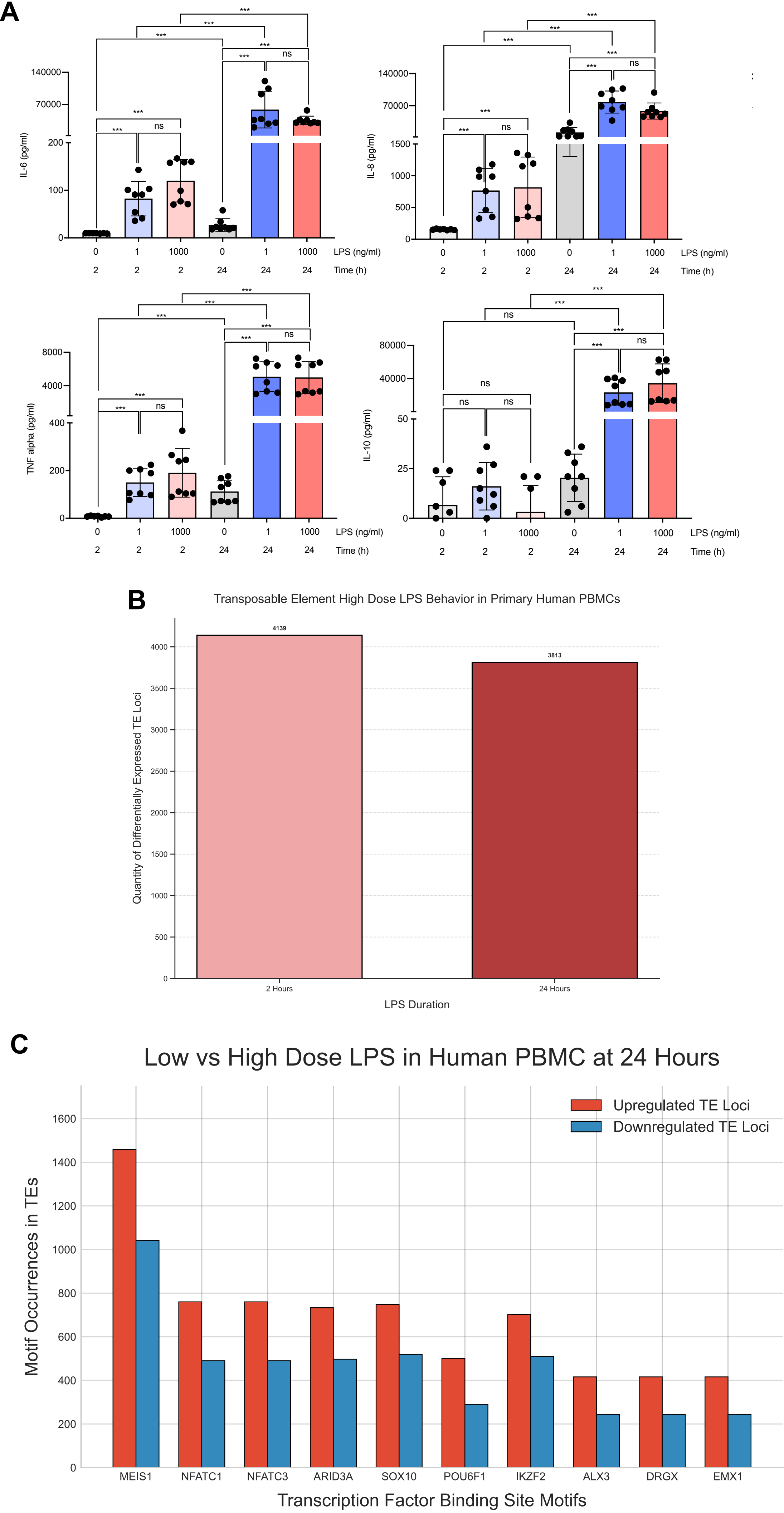

A
IL-6 (pg/ml)
140000
70000
200
100
0
*** *** *** *** *** ns *** *** ns
0 1 1000 0 1 1000 LPS (ng/ml)
2 2 2 24 24 24 Time (h)
IL-8 (pg/ml)
140000
70000
1500
1000
500
0
*** *** *** *** *** ns *** *** ns
0 1 1000 0 1 1000 LPS (ng/ml)
2 2 2 24 24 24 Time (h)
TNF alpha (pg/ml)
8000
4000
400
200
0
*** *** *** *** *** ns *** *** ns
0 1 1000 0 1 1000 LPS (ng/ml)
2 2 2 24 24 24 Time (h)
IL-10 (pg/ml)
80000
40000
50
25
0
*** *** ns *** *** ns ns ns ns
0 1 1000 0 1 1000 LPS (ng/ml)
2 2 2 24 24 24 Time (h)
B
Transposable Element High Dose LPS Behavior in Primary Human PBMCs
Quantity of Differentially Expressed TE Loci
4000
3500
3000
2500
2000
1500
1000
500
0
4139
3813
2 Hours
24 Hours
LPS Duration
C
Low vs High Dose LPS in Human PBMC at 24 Hours
Upregulated TE Loci
Downregulated TE Loci
Motif Occurrences in TEs
1600
1400
1200
1000
800
600
400
200
0
MEIS1
NFATC1
NFATC3
ARID3A
SOX10
POU6F1
IKZF2
ALX3
DRGX
EMX1
Transcription Factor Binding Site Motifs

**Supplemental Figure 2:** A) ELISA results for inflammatory factors from human primary PBMCs stimulated with either low- or high-dose LPS for 2 or 24 hours B) Barplot showing number of significant differentially expressed TE loci in human primary cells following high dose (1000ng) LPS stimulation for either 2 or 24 hours. C) Barplot of the 10 transcription factor binding motifs that differ most in frequency between transposable element loci that are upregulated versus downregulated after 24h of low- or high-dose LPS exposure

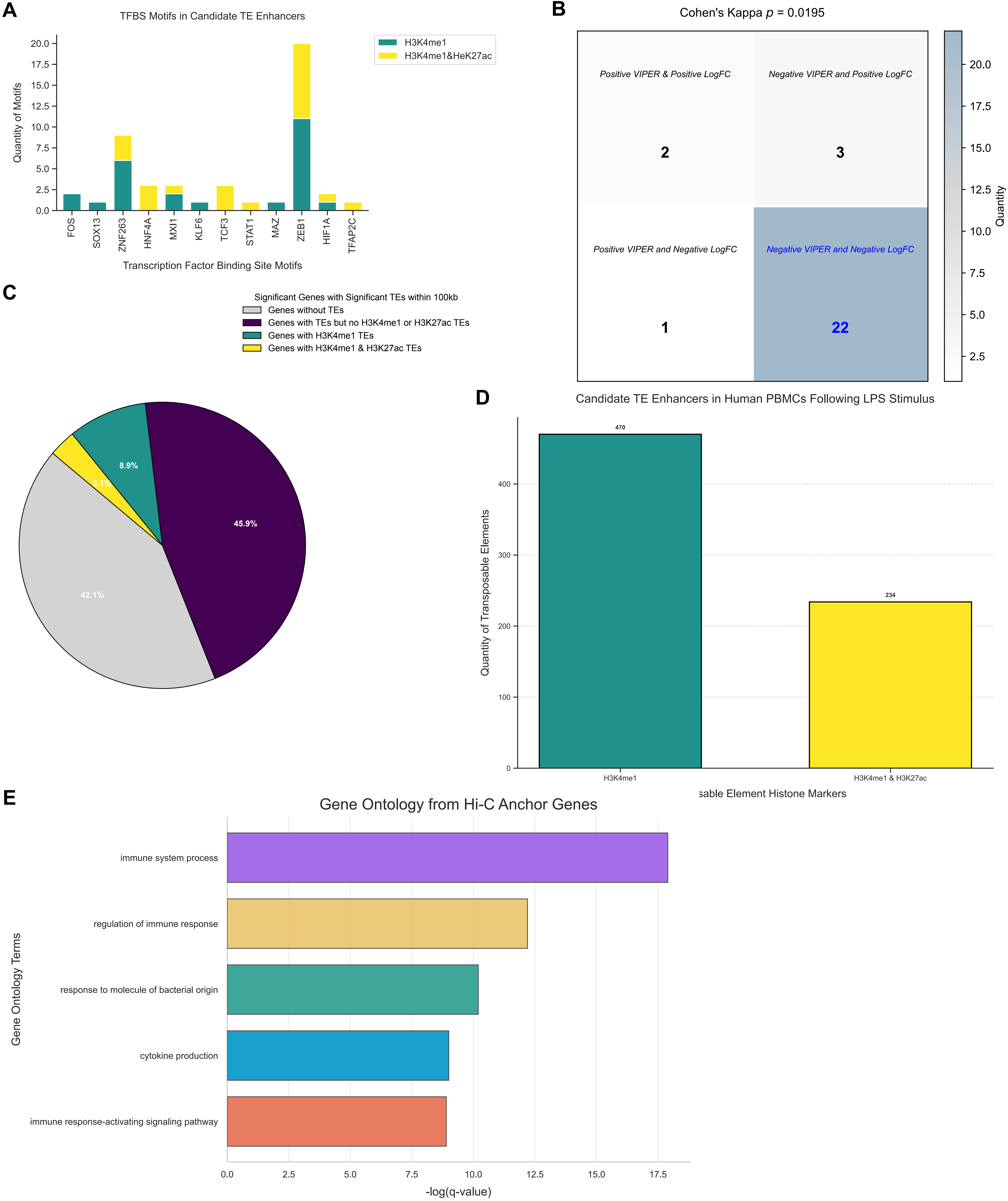

A
TFBS Motifs in Candidate TE Enhancers
Quantity of Motifs
20.0
17.5
15.0
12.5
10.0
7.5
5.0
2.5
0.0
FOS
SOX13
ZNF263
HNF4A
MXI1
KLF6
TCF3
STAT1
MAZ
ZEB1
HIF1A
TFAP2C
Transcription Factor Binding Site Motifs
H3K4me1
H3K4me1&HeK27ac
B
Cohen's Kappa p = 0.0195
Positive VIPER & Positive LogFC
2
Negative VIPER and Positive LogFC
3
Positive VIPER and Negative LogFC
1
Negative VIPER and Negative LogFC
22
20.0
17.5
15.0
12.5
10.0
7.5
5.0
2.5
Quantity
C
Significant Genes with Significant TEs within 100kb
Genes without TEs
Genes with TEs but no H3K4me1 or H3K27ac TEs
Genes with H3K4me1 TEs
Genes with H3K4me1 & H3K27ac TEs
8.9%
3.1%
45.9%
42.1%
D
Candidate TE Enhancers in Human PBMCs Following LPS Stimulus
Quantity of Transposable Elements
400
300
200
100
0
470
234
H3K4me1
H3K4me1 & H3K27ac
sable Element Histone Markers
E
Gene Ontology from Hi-C Anchor Genes
Gene Ontology Terms
immune system process
regulation of immune response
response to molecule of bacterial origin
cytokine production
immune response-activating signaling pathway
0.0
2.5
5.0
7.5
10.0
12.5
15.0
17.5
-log(q-value)

**Supplemental Figure 3:** A) Barplot showing transcription factor binding motifs in differentially expressed TEs that are shared with differentially expressed gene. Teal indicates the TE overlaps a H3K4me1 marker in primary human mononuclear cells. Yellow indicates overlap with both a H3K4me1 and H3K27ac markers in the same cell type. B) Contingency table with each cell showing direction of VIPER score and expression logFC. A total of 24/28 queried genes had concordance between VIPER and logFC values. Significance assessed with Cohen’s Kappa. C) Pie plot showing portion of genes that have a differentially expressed TEs within 100kb. Gray indicates no TEs; violent indicates a TE with no Roadmap H3k4me1 or H3K27ac markers; teal indicates a TE overlapping a H3K4me1 marker; gold indicates a TE overlapping both H3K4me1 and H3K27ac markers. D) Barplot of differentially expressed TEs from Harrison which overlap H3K4me1 alone or H3K4me1 and H3K27ac markers. E) Bar plot of gene ontology terms from differentially expressed anchor genes that are connected by a differential Hi-C loop to a TE loci that overlaps a differentially expressed H3K27ac marker in human macrophages exposed to LPS.

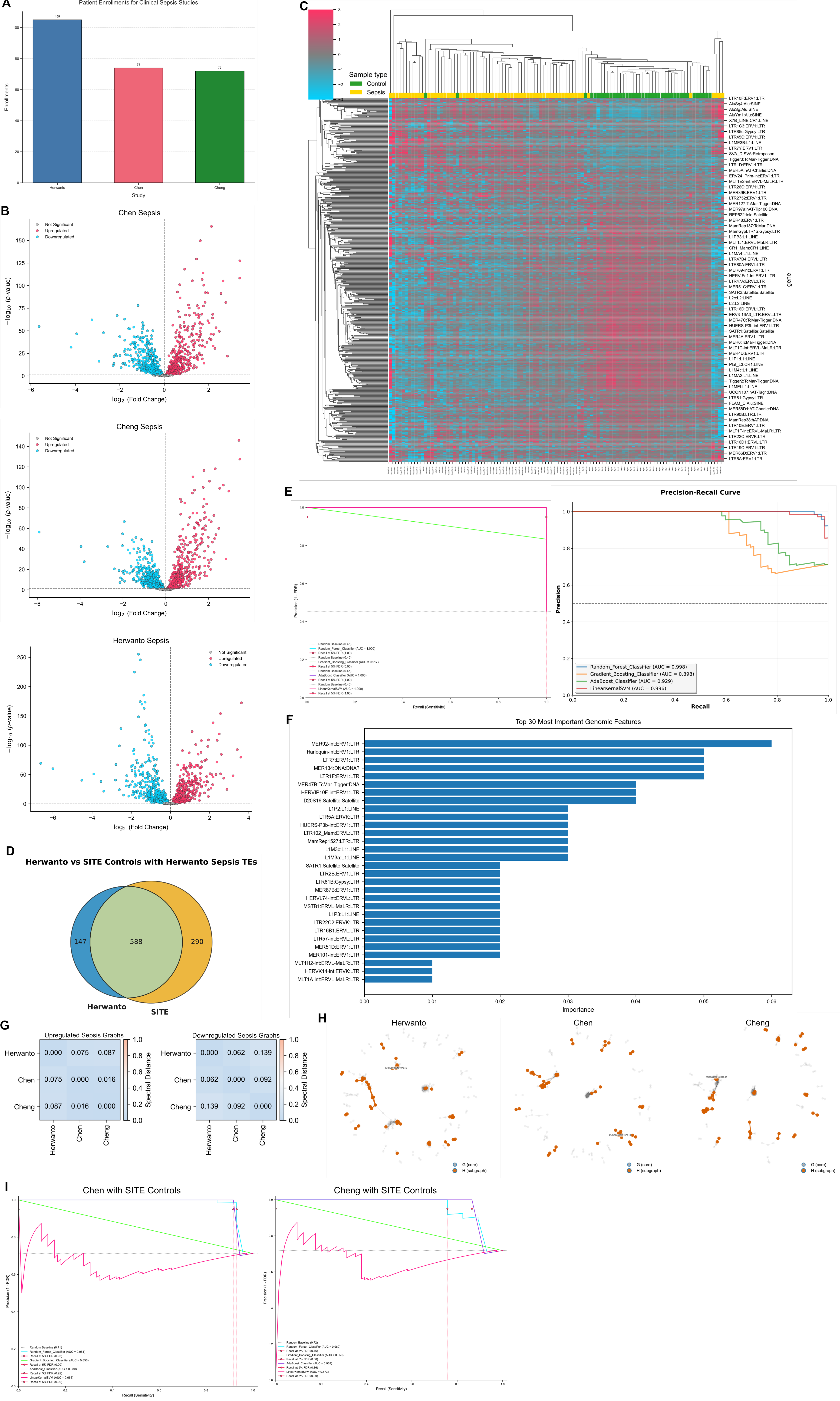

A
Patient Enrollments for Clinical Sepsis Studies
Enrollments
0 20 40 60 80 100
105
74
72
Herwanto
Chen
Cheng
Study
B
Chen Sepsis
Not Significant
Upregulated
Downregulated
$-\log_{10}$ ($p$-value)
0 25 50 75 100 125 150
−6 −4 −2 0 2
$\log_2$ (Fold Change)
Cheng Sepsis
Not Significant
Upregulated
Downregulated
$-\log_{10}$ ($p$-value)
0 20 40 60 80 100 120 140
−6 −4 −2 0 2
$\log_2$ (Fold Change)
Herwanto Sepsis
Not Significant
Upregulated
Downregulated
$-\log_{10}$ ($p$-value)
0 50 100 150 200 250
−6 −4 −2 0 2 4
$\log_2$ (Fold Change)
C
3 2 1 0 −1 −2 −3
Sample type
Control
Sepsis
LTR10F:ERV1:LTR
AluSq4:Alu:SINE
AluSg:Alu:SINE
AluYm1:Alu:SINE
X7B_LINE:CR1:LINE
LTR1C3:ERV1:LTR
LTR85c:Gypsy:LTR
LTR45C:ERV1:LTR
L1ME3B:L1:LINE
LTR7Y:ERV1:LTR
SVA_D:SVA:Retroposon
Tigger3:TcMar-Tigger:DNA
LTR1D:ERV1:LTR
MER5A:hAT-Charlie:DNA
ERV24_Prim-int:ERV1:LTR
MLT1E2-int:ERVL-MaLR:LTR
LTR26C:ERV1:LTR
MER39B:ERV1:LTR
LTR2752:ERV1:LTR
MER127:TcMar-Tigger:DNA
MER97a:hAT-Tip100:DNA
REP522:telo:Satellite
MER48:ERV1:LTR
MamRep137:TcMar:DNA
MamGypLTR1a:Gypsy:LTR
L1PB3:L1:LINE
MLT1J1:ERVL-MaLR:LTR
CR1_Mam:CR1:LINE
L1MA4:L1:LINE
LTR47B4:ERVL:LTR
LTR80A:ERVL:LTR
MER89-int:ERV1:LTR
HERV-Fc1-int:ERV1:LTR
LTR47A:ERVL:LTR
MER51C:ERV1:LTR
SATR2:Satellite:Satellite
L2c:L2:LINE
L2:L2:LINE
LTR16D:ERVL:LTR
ERV3-16A3_LTR:ERVL:LTR
MER47C:TcMar-Tigger:DNA
HUERS-P3b-int:ERV1:LTR
SATR1:Satellite:Satellite
MER4A:ERV1:LTR
MER6:TcMar-Tigger:DNA
MLT1C-int:ERVL-MaLR:LTR
MER4D:ERV1:LTR
L1P1:L1:LINE
Plat_L3:CR1:LINE
L1M4c:L1:LINE
L1MA2:L1:LINE
Tigger2:TcMar-Tigger:DNA
L1MEf:L1:LINE
UCON107:hAT-Tag1:DNA
LTR81:Gypsy:LTR
FLAM_C:Alu:SINE
MER58D:hAT-Charlie:DNA
LTR90B:LTR:LTR
MamRep38:hAT:DNA
LTR10E:ERV1:LTR
MLT1F-int:ERVL-MaLR:LTR
LTR22C:ERVK:LTR
LTR16D1:ERVL:LTR
LTR19C:ERV1:LTR
MER66D:ERV1:LTR
LTR6A:ERV1:LTR
gene
D
Herwanto vs SITE Controls with Herwanto Sepsis TEs
147
588
290
Herwanto
SITE
E
Precision (1 - FDR)
0.0 0.2 0.4 0.6 0.8 1.0
Random Baseline (0.45)
Random_Forest_Classifier (AUC = 1.000)
Recall at 5% FDR (1.00)
Random Baseline (0.45)
Gradient_Boosting_Classifier (AUC = 0.917)
Recall at 5% FDR (0.00)
Random Baseline (0.45)
AdaBoost_Classifier (AUC = 1.000)
Recall at 5% FDR (1.00)
Random Baseline (0.45)
LinearKernalSVM (AUC = 1.000)
Recall at 5% FDR (1.00)
0.0 0.2 0.4 0.6 0.8 1.0
Recall (Sensitivity)
Precision-Recall Curve
Precision
0.0 0.2 0.4 0.6 0.8 1.0
Random_Forest_Classifier (AUC = 0.998)
Gradient_Boosting_Classifier (AUC = 0.898)
AdaBoost_Classifier (AUC = 0.929)
LinearKernalSVM (AUC = 0.996)
0.0 0.2 0.4 0.6 0.8 1.0
Recall
F
Top 30 Most Important Genomic Features
MER92-int:ERV1:LTR
Harlequin-int:ERV1:LTR
LTR7:ERV1:LTR
MER134:DNA:DNA?
LTR1F:ERV1:LTR
MER47B:TcMar-Tigger:DNA
HERVIP10F-int:ERV1:LTR
D20S16:Satellite:Satellite
L1P2:L1:LINE
LTR5A:ERVK:LTR
HUERS-P3b-int:ERV1:LTR
LTR102_Mam:ERVL:LTR
MamRep1527:LTR:LTR
L1M3c:L1:LINE
L1M3a:L1:LINE
SATR1:Satellite:Satellite
LTR2B:ERV1:LTR
LTR81B:Gypsy:LTR
MER87B:ERV1:LTR
HERVL74-int:ERVL:LTR
MSTB1:ERVL-MaLR:LTR
L1P3:L1:LINE
LTR22C2:ERVK:LTR
LTR16B1:ERVL:LTR
LTR57-int:ERVL:LTR
MER51D:ERV1:LTR
MER101-int:ERV1:LTR
MLT1H2-int:ERVL-MaLR:LTR
HERVK14-int:ERVK:LTR
MLT1A-int:ERVL-MaLR:LTR
0.00 0.01 0.02 0.03 0.04 0.05 0.06
Importance
G
Upregulated Sepsis Graphs
Herwanto 0.000 0.075 0.087
Chen 0.075 0.000 0.016
Cheng 0.087 0.016 0.000
Herwanto Chen Cheng
0.0 0.2 0.4 0.6 0.8 1.0
Spectral Distance
Downregulated Sepsis Graphs
Herwanto 0.000 0.062 0.139
Chen 0.062 0.000 0.092
Cheng 0.139 0.092 0.000
Herwanto Chen Cheng
0.0 0.2 0.4 0.6 0.8 1.0
Spectral Distance
H
Herwanto
ENSG00000161970.15
G (core)
H (subgraph)
Chen
ENSG00000161970.15
G (core)
H (subgraph)
Cheng
ENSG00000161970.15
G (core)
H (subgraph)
I
Chen with SITE Controls
Precision (1 - FDR)
0.0 0.2 0.4 0.6 0.8 1.0
Random Baseline (0.71)
Random_Forest_Classifier (AUC = 0.981)
Recall at 5% FDR (0.93)
Gradient_Boosting_Classifier (AUC = 0.856)
Recall at 5% FDR (0.00)
AdaBoost_Classifier (AUC = 0.980)
Recall at 5% FDR (0.92)
LinearKernalSVM (AUC = 0.666)
Recall at 5% FDR (0.00)
0.0 0.2 0.4 0.6 0.8 1.0
Recall (Sensitivity)
Cheng with SITE Controls
Precision (1 - FDR)
0.0 0.2 0.4 0.6 0.8 1.0
Random Baseline (0.72)
Random_Forest_Classifier (AUC = 0.960)
Recall at 5% FDR (0.76)
Gradient_Boosting_Classifier (AUC = 0.859)
Recall at 5% FDR (0.00)
AdaBoost_Classifier (AUC = 0.968)
Recall at 5% FDR (0.86)
LinearKernalSVM (AUC = 0.673)
Recall at 5% FDR (0.00)
0.0 0.2 0.4 0.6 0.8 1.0
Recall (Sensitivity)

**Supplemental Figure 4:** A) Barplot showing enrollment numbers for the Herwanto, Chen, and Cheng clinical studies that investigate human sepsis with bulk-RNA sequencing. B) Volcano plots showing differential TE subfamilies in Chen, Cheng, and Herwanto sepsis when compared against SITE controls. Significance determined as q-values less than 0.05, with p-values plots. C) Heatmap of Herwanto controls and sepsis samples using the conserved set of TEs. Herwanto controls segregate cleanly from Herwanto sepsis samples. D) Venn diagram of significant TE subfamilies resulting from Herwanto controls versus Herwanto sepsis and SITE controls versus Herwanto sepsis. E) Precision-recall curves of four interpretable models. The Chen curve shows model performance on validation data including Chen sepsis samples with SITE controls. The Herwanto curve shows the precision-recall on test data. The model was trained on Herwanto controls and Herwanto sepsis samples with the task of predicting sepsis from controls. F) Barplot of feature importances for Random Forest model that was a top performing predictor of sepsis versus controls. The LTR subfamily predominates the features with highest importance in the model. G) Heatmaps showing Laplacian spectral distances of co-expression graph for Herwanto, Chen, and Cheng datasets. Low spectral distance indicates high graph structural similarity (connections between TEs and genes), while high spectral distance indicates low structural similarity. Both upregulated and downregulated graphs had low spectral distance indicating high structural similarity among their sepsis. H) Graphs of conserved downregulated sepsis network in Herwanto, Chen, and Cheng datasets. I) Precision-recall curves of four interpretable models predicting sepsis from SITE controls using the conserved upregulated TE-network as model features. Training and testing learned to predict sepsis from controls using Herwanto data exclusively. Precision-recall curves show model performance on validation data which was Chen sepsis with SITE controls and Cheng sepsis with SITE controls.

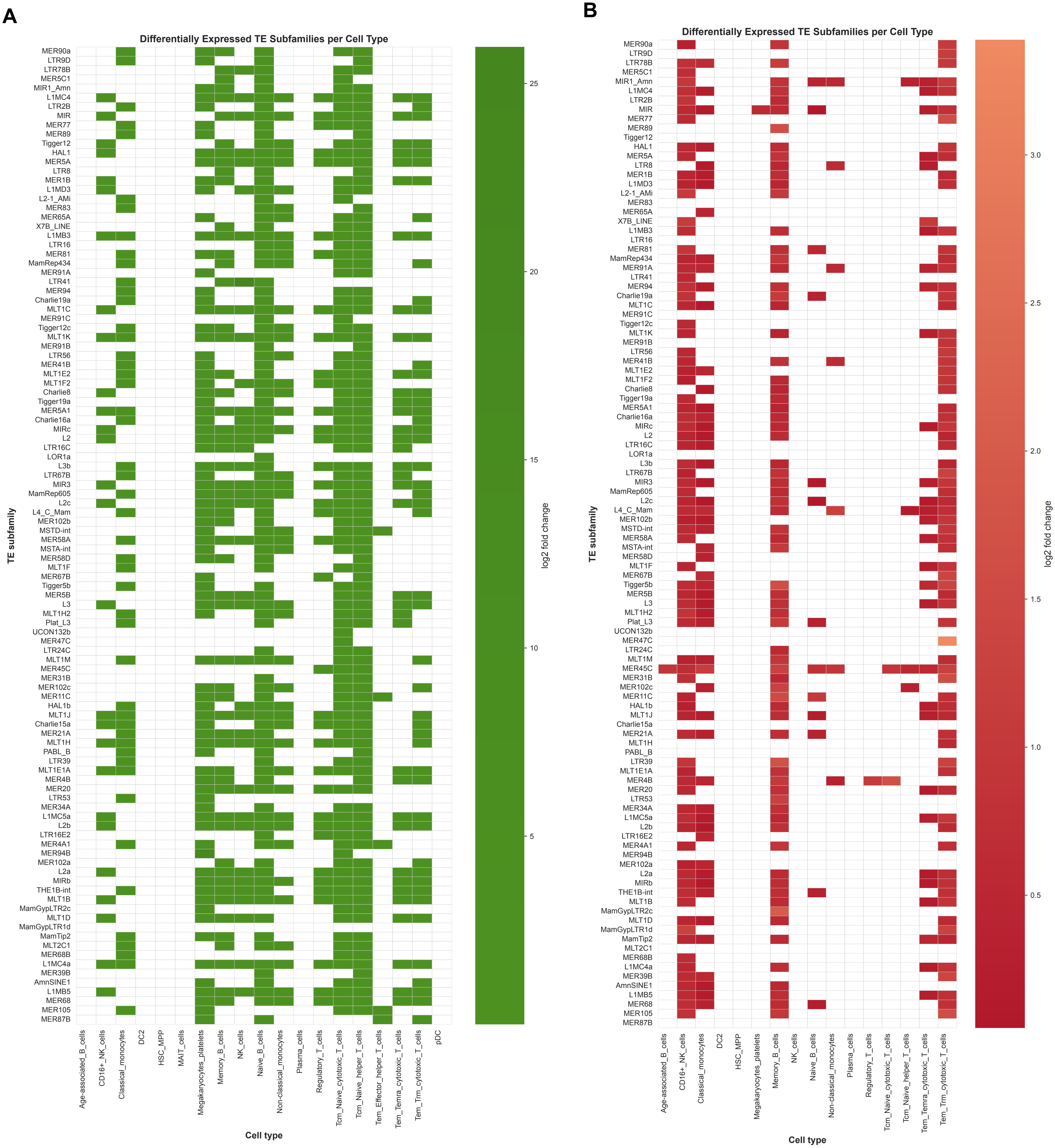

A
Differentially Expressed TE Subfamilies per Cell Type
TE subfamily
MER90a
LTR9D
LTR78B
MER5C1
MIR1_Amn
L1MC4
LTR2B
MIR
MER77
MER89
Tigger12
HAL1
MER5A
LTR8
MER1B
L1MD3
L2-1_AMi
MER83
MER65A
X7B_LINE
L1MB3
LTR16
MER81
MamRep434
MER91A
LTR41
MER94
Charlie19a
MLT1C
MER91C
Tigger12c
MLT1K
MER91B
LTR56
MER41B
MLT1E2
MLT1F2
Charlie8
Tigger19a
MER5A1
Charlie16a
MIRc
L2
LTR16C
LOR1a
L3b
LTR67B
MIR3
MamRep605
L2c
L4_C_Mam
MER102b
MSTD-int
MER58A
MSTA-int
MER58D
MLT1F
MER67B
Tigger5b
MER5B
L3
MLT1H2
Plat_L3
UCON132b
MER47C
LTR24C
MLT1M
MER45C
MER31B
MER102c
MER11C
HAL1b
MLT1J
Charlie15a
MER21A
MLT1H
PABL_B
LTR39
MLT1E1A
MER4B
MER20
LTR53
MER34A
L1MC5a
L2b
LTR16E2
MER4A1
MER94B
MER102a
L2a
MIRb
THE1B-int
MLT1B
MamGypLTR2c
MLT1D
MamGypLTR1d
MamTip2
MLT2C1
MER68B
L1MC4a
MER39B
AmnSINE1
L1MB5
MER68
MER105
MER87B
Age-associated_B_cells
CD16+_NK_cells
Classical_monocytes
DC2
HSC_MPP
MAIT_cells
Megakaryocytes_platelets
Memory_B_cells
NK_cells
Naive_B_cells
Non-classical_monocytes
Plasma_cells
Regulatory_T_cells
Tcm_Naive_cytotoxic_T_cells
Tcm_Naive_helper_T_cells
Tem_Effector_helper_T_cells
Tem_Temra_cytotoxic_T_cells
Tem_Trm_cytotoxic_T_cells
pDC
Cell type
25
20
15
10
5
log2 fold change
B
Differentially Expressed TE Subfamilies per Cell Type
TE subfamily
MER90a
LTR9D
LTR78B
MER5C1
MIR1_Amn
L1MC4
LTR2B
MIR
MER77
MER89
Tigger12
HAL1
MER5A
LTR8
MER1B
L1MD3
L2-1_AMi
MER83
MER65A
X7B_LINE
L1MB3
LTR16
MER81
MamRep434
MER91A
LTR41
MER94
Charlie19a
MLT1C
MER91C
Tigger12c
MLT1K
MER91B
LTR56
MER41B
MLT1E2
MLT1F2
Charlie8
Tigger19a
MER5A1
Charlie16a
MIRc
L2
LTR16C
LOR1a
L3b
LTR67B
MIR3
MamRep605
L2c
L4_C_Mam
MER102b
MSTD-int
MER58A
MSTA-int
MER58D
MLT1F
MER67B
Tigger5b
MER5B
L3
MLT1H2
Plat_L3
UCON132b
MER47C
LTR24C
MLT1M
MER45C
MER31B
MER102c
MER11C
HAL1b
MLT1J
Charlie15a
MER21A
MLT1H
PABL_B
LTR39
MLT1E1A
MER4B
MER20
LTR53
MER34A
L1MC5a
L2b
LTR16E2
MER4A1
MER94B
MER102a
L2a
MIRb
THE1B-int
MLT1B
MamGypLTR2c
MLT1D
MamGypLTR1d
MamTip2
MLT2C1
MER68B
L1MC4a
MER39B
AmnSINE1
L1MB5
MER68
MER105
MER87B
Age-associated_B_cells
CD16+_NK_cells
Classical_monocytes
DC2
HSC_MPP
Megakaryocytes_platelets
Memory_B_cells
NK_cells
Naive_B_cells
Non-classical_monocytes
Plasma_cells
Regulatory_T_cells
Tcm_Naive_cytotoxic_T_cells
Tcm_Naive_helper_T_cells
Tem_Temra_cytotoxic_T_cells
Tem_Trm_cytotoxic_T_cells
Cell type
3.0
2.5
2.0
1.5
1.0
0.5
log2 fold change

**Supplemental Figure 5:** A) Heatmap showing significant expression of a conserved upregulated TE subfamily across cell types in survivors of sepsis. B) Heatmap showing significant expression of a conserved upregulated TE subfamily across cell types in sepsis mortalities.

**Supplementary Table 1.** Clinical characteristics of patients with sepsis from the SITE cohort analyzed in Figure 5.

| Patient ID | Age (years) | Sex | Sepsis type | Etiology | Culture | ESR (mm/h) | CRP (mg/L) | PCT (µg/L) | WBC ($\times 10^9$/L) | PLT ($\times 10^9$/L) |
| --- | --- | --- | --- | --- | --- | --- | --- | --- | --- | --- |
| SITE-Sepsis-1 | 25 | M | Pneumosepsis | Bacterial | GN, GP | 26 | 479.8 | 8.24 | 3.7 | 125 |
| SITE-Sepsis-2 | 24 | F | Pneumosepsis | Bacterial | GN, GP | 35 | 393 | 36.21 | 20.5 | 209 |
| SITE-Sepsis-3 | 78 | M | Wound infection | Bacterial | No growth | >100 | 115.6 | 1.54 | 14.7 | 294 |
| SITE-Sepsis-4 | 89 | M | Pneumosepsis | Bacterial | Mixed species | 99 | 353.2 | 3.3 | 14.9 | 205 |
| SITE-Sepsis-5 | 31 | M | Pneumosepsis | Bacterial | Mixed species | 95 | 310.6 | 13.15 | 14.9 | 76 |
| SITE-Sepsis-6 | 78 | F | Pneumosepsis | Viral | HSV | >100 | 61.2 | 0.05 | 10.4 | 160 |
| SITE-Sepsis-7 | 91 | F | Urosepsis | Bacterial | Mixed species | 87 | 197.5 | 17.59 | 13.8 | 214 |

*Abbreviations:* CRP, C-reactive protein; ESR, erythrocyte sedimentation rate; F, female; GN, Gram-negative bacteria; GP, Gram-positive bacteria; HSV, herpes simplex virus; M, male; PCT, procalcitonin; PLT, platelet count; WBC, white blood cell count.

### Supplemental Document 1

SITE Clinical Interview Questions:

1. What medications do you take daily, weekly, and monthly?

2. If you know them, what are the doses of these medications?

3. To the best of your knowledge, within the last month have you had any bacterial or viral infections which made you feel ill?

4. In the last month have you been on antibiotics?

5. In the last month have you been on antivirals?

6. In the last month have you received chemotherapy for cancer?

7. In the last month have you been admitted to the hospital?

8. Have you ever been diagnosed with an autoimmune disease which requires you to be on long-term immunosuppression?

9. Are you the recipient of a transplanted organ?

10. Are you able to walk up a flight of stairs unhindered by muscle, joint, or chest pain?
